# Physiological plasticity underlies ecological stability of a recurrent gut microbiome

**DOI:** 10.64898/2026.12.18.775336

**Authors:** Robert J. Scheffler, Julia A. Braeuer, Kent Masakazu Kotaka, Daniel R. Amor, Andrew D. Letten, William B. Ludington

## Abstract

Recurrent microbial communities are assemblages of organisms that are found repeatedly across space and time and are important both for organismal health and industrial processes. However, the high species complexity of many recurrent communities and the stochastic variation in their assembly have precluded detailed studies of the mechanisms of their stability. Here we examined a recurrent gut microbiome composed of *Lactiplantibacillus plantarum* and *Acetobacter pasteurianus*, which co-persisted for over 20 years in a captive *Drosophila melanogaster* population. We examined the stability of the community both in ecological growth assays and physiological measurements of gene expression, comparing the performance of co-cultures to monocultures. Despite overlapping niches, the strains coexisted under nutrient limitation conditions where competition should be strongest, with co-culture producing up to *≈* 4-fold greater biomass than the sum of the monocultures. Contrary to conventional assumptions in consumer-resource theory, in co-culture, each species shifted their growth response to nutrients, expanding their niche and increasing nutrient colimitation. Transcriptomic analysis indicated that co-culture induced a distinct physiological state not reproduced by varying supplied nutrient concentrations in monoculture, indicating that phyiological adaptation and not just cross feeding lead to stability. Together, these data show that the apparent ecological stability of members of recurrent communities is supported by active physiological adaptation.

## Introduction

Recurrent microbial communities are assemblages of organisms that are repeatedly found across space and time. The long-term stable diversity of these communities supports essential functions in ecosystems, animal hosts, and industry. Examples include the host specificity of gut microbiome compositions (1), reproducibility of food fermentations like sourdough (2) and cacao (3), and denitrifier communities of wastewater treatment plants (4). In animal guts, interactions among bacteria influence host nutrition, development, and resistance to infection (5–10). In fermented foods, microbial activities drive the development of desired aromas and acidification that is critical to prevent spoilage (2, 11, 12).

While stochastic variation and shifts in abundances of community members are frequent, the human gut microbiome exhibits stability on temporal scales of weeks to years (13) despite continuous introduction of new bacteria, nutrient fluxes, and phage attacks (14–16). The stability of the microbiome has implications for human health with disturbances leading to negative health outcomes (17, 18). Reintroduction of a patients microbiome helps mitigate negative effects (19) further suggesting the benefits of microbiome stability. Understanding the principles of stability in gut microbial communities is therefore critical to the health of humans and other animals worldwide.

This stability likely has origins in both ecology and physiology. Interactions of species within a community can alter productivity and permit coexistence that is not apparent from monoculture growth (14, 20).

Resource supply theory provides a framework for relating species’ growth to nutritional requirements and environmental resource availability (21). Competition can restrict growth, whereas metabolic exchange can expand nutritional niches (22–25). The sign and magnitude of interactions depend on nutritional context (26), and supplementation of extra nutrients can shift a crossfeeding mutualism toward competition or vice versa (27). Bacteria can alter their physiology in response to other species (28, 29), and nutrient exchange can be closely coupled with physiology (30, 31). Theory predicts that metabolic adaptation and transitions between physiological states can promote coexistence (32, 33).

The high species richness of many microbial communities presents a major experimental challenge to studying the multitude of interactions within communities and their implications for stability. Controlled laboratory systems allow bottom up investigations, comparing monocultures to each possible combination of co-cultures in both synthetic communities (24, 34) and consortia reconstructed from natural communities (35–38). Naturally recurring, as opposed to synthetic, animal gut associations provide an opportunity to investigate stable dependencies in co-evolved systems.

We investigated a simple, naturally associated gut microbiome of lactic acid and acetic acid bacteria that exhibits remarkable stability (39, 40). The *Drosophila melanogaster* microbiome is comparably low in species richness, often dominated by roughly five species of lactic acid and acetic acid bacteria (41), with a tractable experimental system allowing detailed investigations of colonization dynamics and host-associated physical niches (39, 42). Interactions in the community influence host fitness (9, 10, 43), including juvenile growth and adult longevity (9, 44–47), and can increase resistance to pathogens (7, 48). In one fly-associated pair, *Lactiplantibacillus plantarum* supplies lactate to *Acetobacter pomorum*, which provides amino acids and vitamins in return (44). These findings motivate examining the nutritional and physiological foundations of coexistence in this minimal, naturally recurring community. More broadly, communities of lactic acid and acetic acid bacteria are prevalent in food fermentations ranging from sourdough, kefir, and kimchi to cacao, coffee, and fermented teas, where they preserve the foods and provide key flavors (2, 11, 12, 49–52).

Here, we combine reciprocal invasion experiments, nutrient gradients, species-resolved growth measurements, and time-resolved transcriptomics in a chemically defined medium developed for this system (53). We observe community stability, superadditive growth, and a distinct transcriptomic signature of co-culture. Our results indicate a combined ecophysiological basis for stable coexistence within a naturally associated gut community.

## Results

### Isolation of *L. plantarum* and *A. pasteurianus* from a long-term stable gut community

We isolated *L. plantarum* and *A. pasteurianus* from a fly population maintained under long-term selection for starvation resistance (SSB), in which the pair had persisted for 20 years and over 100 generations of periodic nutrient deprivation (54) (Table 1). We identified the isolates by 16S amplicon sequencing and sequenced their genomes by a combination of Nanopore long reads and Illumina short reads polishing. Genome annotations predicted multiple auxotrophies in *L. plantarum* for amino acids, vitamins, and nucleotides and a broader biosynthetic repertoire in *A. pasteurianus* (Fig. S1).

**Table 1.**
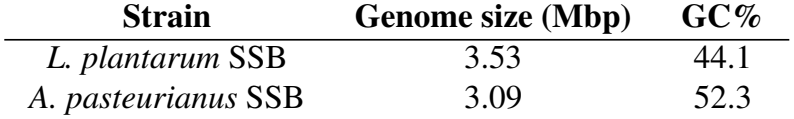
Isolated strains of *L. plantarum* and *A. pasteurianus* from starvation-resistant *D. melanogaster*.

| **Strain** | **Genome size (Mbp)** | **GC%** |
|---|---|---|
| *L. plantarum* SSB | 3.53 | 44.1 |
| *A. pasteurianus* SSB | 3.09 | 52.3 |

### Community yield exceeds the summed monoculture yields at low nutrient supply

We used the sum of the monoculture optical densities (ODs) as a benchmark for community yield (Fig. 1A). Superadditivity, defined here as community biomass exceeding the sum of corresponding monoculture yields, quantifies one form of enhanced performance. Superadditive growth exceeds this yield whereas subadditive growth falls below.

**Fig. 1.**
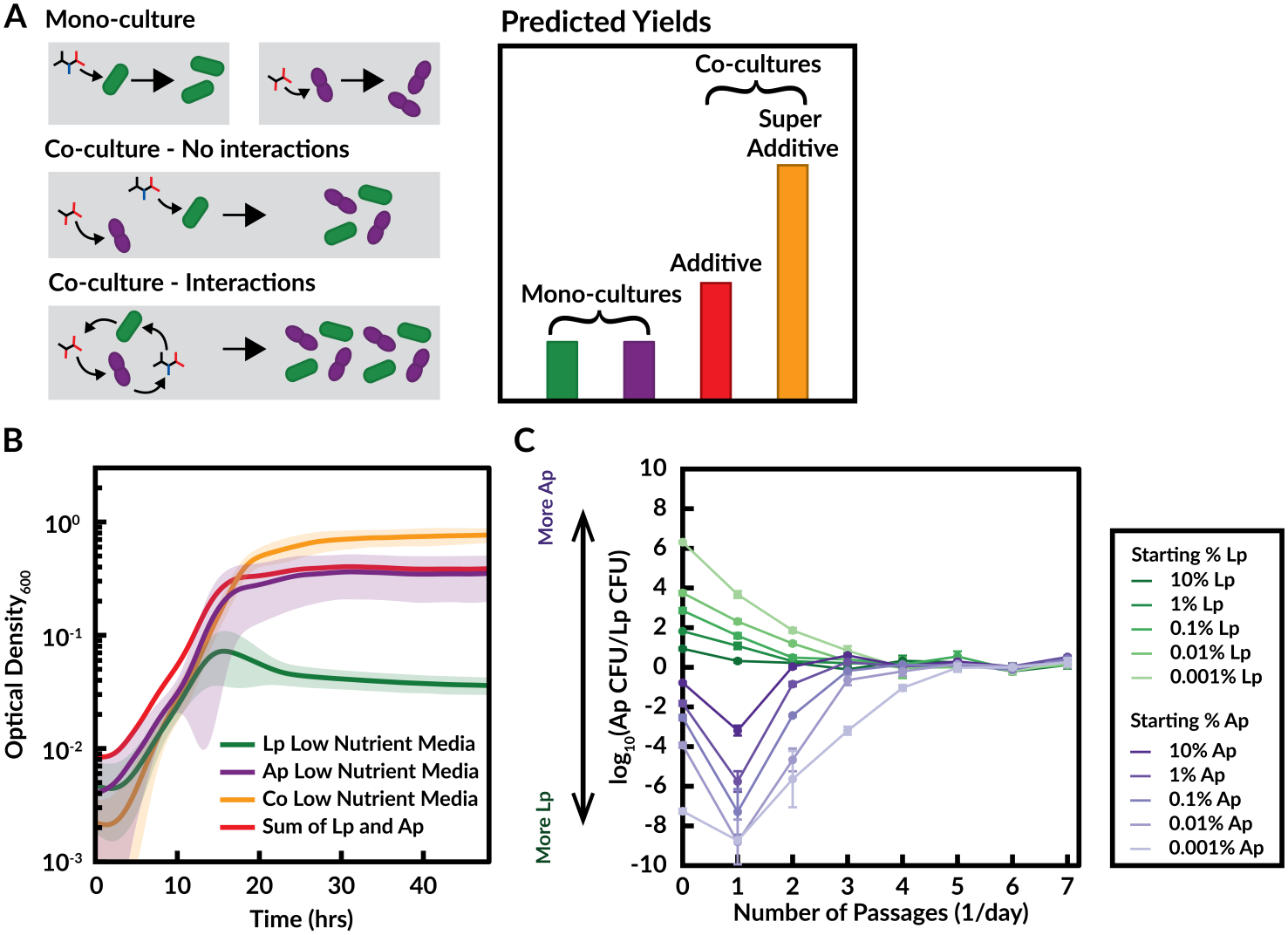
Culturing *L. plantarum* and *A. pasteurianus* together yields higher biomass than predicted. (A) The yield of a co-culture is the sum of the yields of the corresponding monocultures if there are no interactions. Deviations from purely additive yield indicate interactions, e.g. crossfeeding, which can yield superadditivity, as depicted. In this example *L. plantarum* takes consumes amino acids and *A. pasteurianus* consumes lactate both of which are provided in the media. In a crossfeeding example *L. plantarum* makes lactate which *A. pasteurianus* consumes and produces amino acids that *L. plantarum* consumes. (B) OD growth curves of *L. plantarum, A. pasteurianus* and co-culture grown at low nutrient concentrations, 12.5% of the total concentration of carbon and amino acids in CDM. Each species individually grew poorly in the media. Co-culturing the community yields almost twice as much biomass as the sum of the monocultures. *n* = 9 technical replicates from 3 biological replicates; the average is shown with a shaded region of the SD of biological replicates. (C) Invasion assay starting with an inoculum ratio ranging from 10^6^:1 *A. pasteurianus*:*L. plantarum* to 1:10^6^ *A. pasteurianus*:*L. plantarum*. All inocula tested reached a stable population ratio of 1:1 by 5 days. *n* = 3–4 biological replicates per time-point. Mean and SEM are plotted.

To test the hypothesis of superadditivity, we reduced carbon sources (glucose, lactate, and acetate) and amino acids to 12.5% of their maximum concentrations in chemically defined medium (CDM). Both species grew poorly in monoculture at low nutrients, reaching a summed optical density (OD) of about 0.5 (Fig. 1B). Co-culture reached an OD of about 0.9, almost twice the summed monoculture yields (Fig. 1B). This increased yield suggests that *L. plantarum* and *A. pasteurianus* interact when nutrients are low. At full nutrients, co-culture yield was subadditive (Fig. S2), indicating that resources became limiting for both species sooner than at low nutrients.

### L. plantarum and *A. pasteurianus* stably coexist *in vitro*

To better understand the recurrent nature of *L. plantarum* and *A. pasteurianus* cultures, we tested the ability of both species to invade when rare, an ecological criterion for stable coexistence (55). Starting with inoculum ratios of 1 : 1 to 10^−6^, both *L. plantarum* and *A. pasteurianus* were able to invade the other species over 7 days of daily passaging at a 10^−2^ dilution to fresh CDM (Fig. 1C, S3). All cultures tested reach a stable equilibrium population ratio of 1 : 1 by 5 days of passaging (Fig. 1C) with CFU loads of ∼ 10^9^ for both species at the end of the experiment (Fig. S3). These results indicate that both species can stably coexist *in vitro* regardless of the starting inoculum.

### *L. plantarum* and *A. pasteurianus* monocultures have complementary nutrient requirements

To investigate the nutrient basis of the observed stability and superadditivity, we grew each species in cell free spent media from the other species, finding strong growth (Fig. S4) indicative of metabolic compatibility.

To quantify the nutrient niche of each species we made gradients of each nutrient group in CDM and measured growth. Decreasing carbon, casamino acids, or vitamins limited the yield of *L. plantarum*, consistent with genomic predictions that *L. plantarum* is auxotrophic for multiple amino acids and vitamins as well as its need for a carbon source (Fig. S5, S1). *A. pasteurianus* showed decreases in growth rate as carbon sources decreased and little change as all other nutrient groups decreased, consistent with genomic predictions that indicate its ability to synthesize most components for growth (Fig. S5, S1). For both species, there was a decrease in yield in response to carbon and amino acid limitation (Fig. S5). *L. plantarum* also showed a decrease in growth as a function of vitamins and minerals and metals (Fig. S5). In general, *A. pasteurianus* grew at higher rates than *L. plantarum* at lower concentrations of nutrients, predicting that it should out-compete *L. plantarum* under most conditions, in spite of the observed stability.

### 2*D* nutrient gradients on carbon and amino acids indicate significant niche overlap

Competing species can coexist when each specializes in a different part of the niche (21, 56). To examine the discrepancy between the observed niche overlap and stability of the two species, we further quantified individual growth responses of the species on 2*D* gradients of carbon versus casamino acids. Amino acids can contribute to citric acid cycle substrates, converting them to carbon sources, which might make them substitutable. However, the yield and growth rate of *L. plantarum* were limited by both carbon and amino acids, with no growth in the absence of either resource, indicating that the resources are essential (Fig. 2A, S6A). For *A. pasteurianus*, carbon and amino acids were substitutable, with carbon showing growth suppression at high concentrations (Fig. 2B, S6B). The species showed considerable overlap in nutrient utilization, suggesting that *A. pasteurianus*, the stronger competitor in monoculture growth, should win out.

**Fig. 2.**
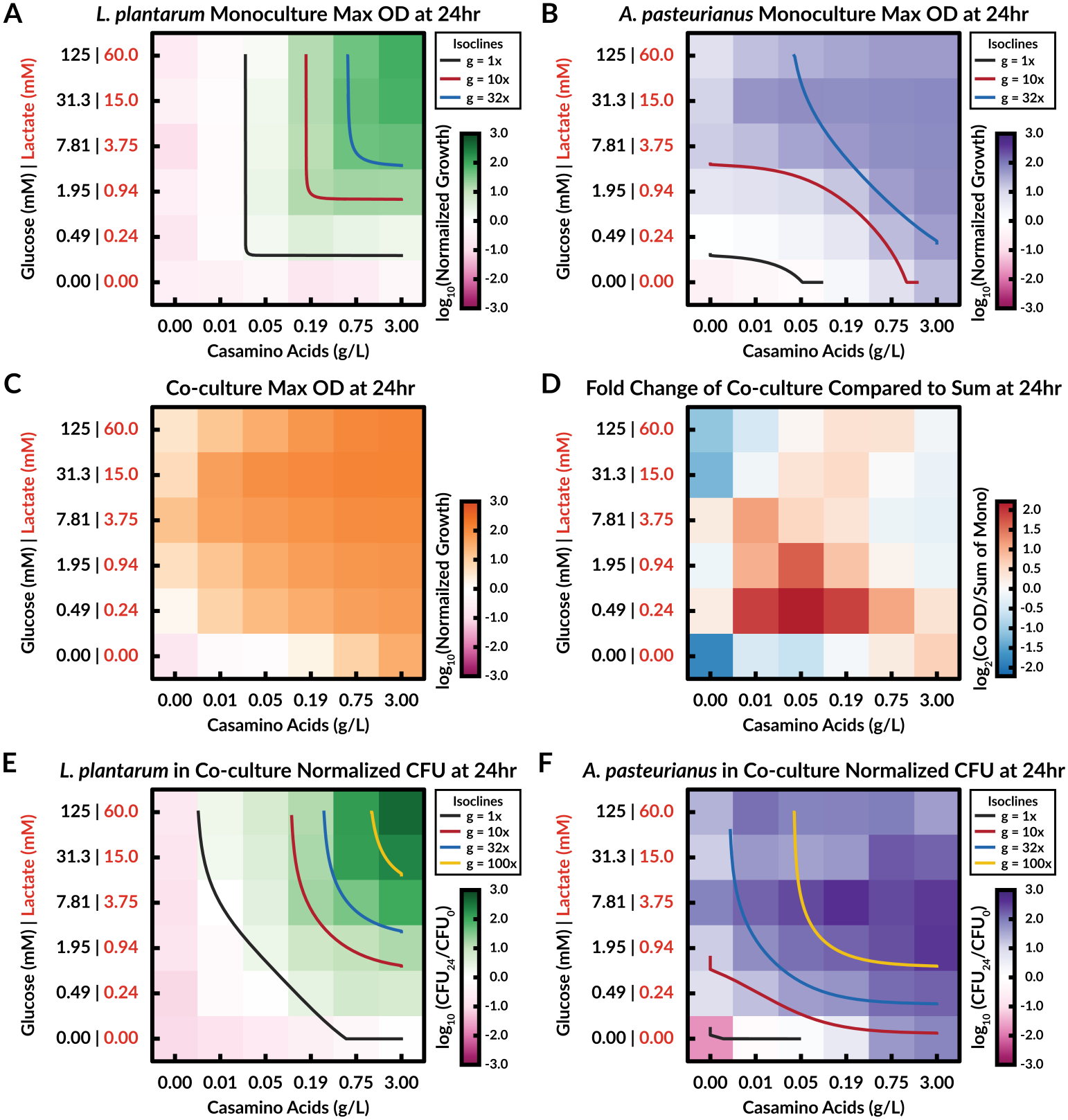
Co-culture improves growth and changes the niche for *L. plantarum* and *A. pasteurianus*. (A) *L. plantarum* yield was limited by carbon and amino acids with both strictly essential. (B) *A. pasteurianus* yield was limited by carbon and amino acids, which were substitutable for growth, with maximal yield at less than full carbon, indicating inhibition. (C) Co-culture OD at 24 h over a 2*D* gradient of carbon and amino acids. Higher yields are seen at lower nutrient levels as compared to the monoculture data. (D) Fold change of the yield at 24 h compared to the sum of the monocultures indicates superadditivity at low nutrients. (A-D) Average of n= 6-12 technical replicates from 3-6 biological replicates. (E) CFU counts of *L. plantarum* in co-culture at 24 h were generally higher than monoculture indicating an expansion of niche compared to panel A. (F) CFU counts of *A. pasteurianus* in co-culture at 24 h were generally higher than in monoculture indicating an expansion of the niche. (E,F) Limit of detection 5000 CFU/ml. Averages of n = 8 biological replicates. Growth isoclines indicate equal growth rates on the 2*D* resource gradient and are fits of a Monod-based yield (Eq. 1, see SI).

### Co-culture expands the niche

To assess stable coexistence of the pair across the 2*D* gradient, we measured the growth in co-culture and calculated the fold change between the co-culture and the sum of the monocultures (Fig. 2C,D), finding that the co-culture resulted in superadditivity over the majority of conditions, particularly at low carbon and amino acids, where both species showed limited growth in monoculture.

To determine which species was responsible for the additional yield, we counted CFUs for each species on selective growth media. Both species persisted after 24 h of growth, with *L. plantarum* growth temporally preceding *A. pasteurianus* growth by 5 h (Fig. S7). *L. plantarum* had an expanded niche beyond monoculture data (Fig. 2E), contradicting the prediction that it should be outcompeted by *A. pasteurianus. A. pasteurianus* also grew at lower amounts of nutrients in co-culture than in monoculture (Fig. 2F). This increased growth indicates an expanded realized niche compared to the fundamental niche.

### Co-culture changes the growth response to nutrients

Consumer resource models use growth as a function of different nutrient levels to predict microbial species growth in communities (21, 56). When plotted the growth of *L. plantarum* and *A. pasteurianus* in monoculture versus co-culture across the extremes of the 2*D* nutrient gradient, we observed a distinct shift for each species (Fig. S8). This context-dependence of the growth function is important because it suggests fundamental limitations in the structure of consumer-resource models and increased burden to experimental parameterization of the models.

### Co-cultures have increased stability across a range of nutrient conditions

We next used the invasion when rare criterion to assess whether the co-cultures were stable across 7 days of serial transfers to fresh media (Fig. 3). Over a range of nutrient conditions spanning the extremes of the 2*D* gradient both strains invaded when rare, even in conditions where the monocultures fail to grow, e.g. compare mono- and co-culture at 1.56% and 0.39% nutrients (Fig. S8).

**Fig. 3.**
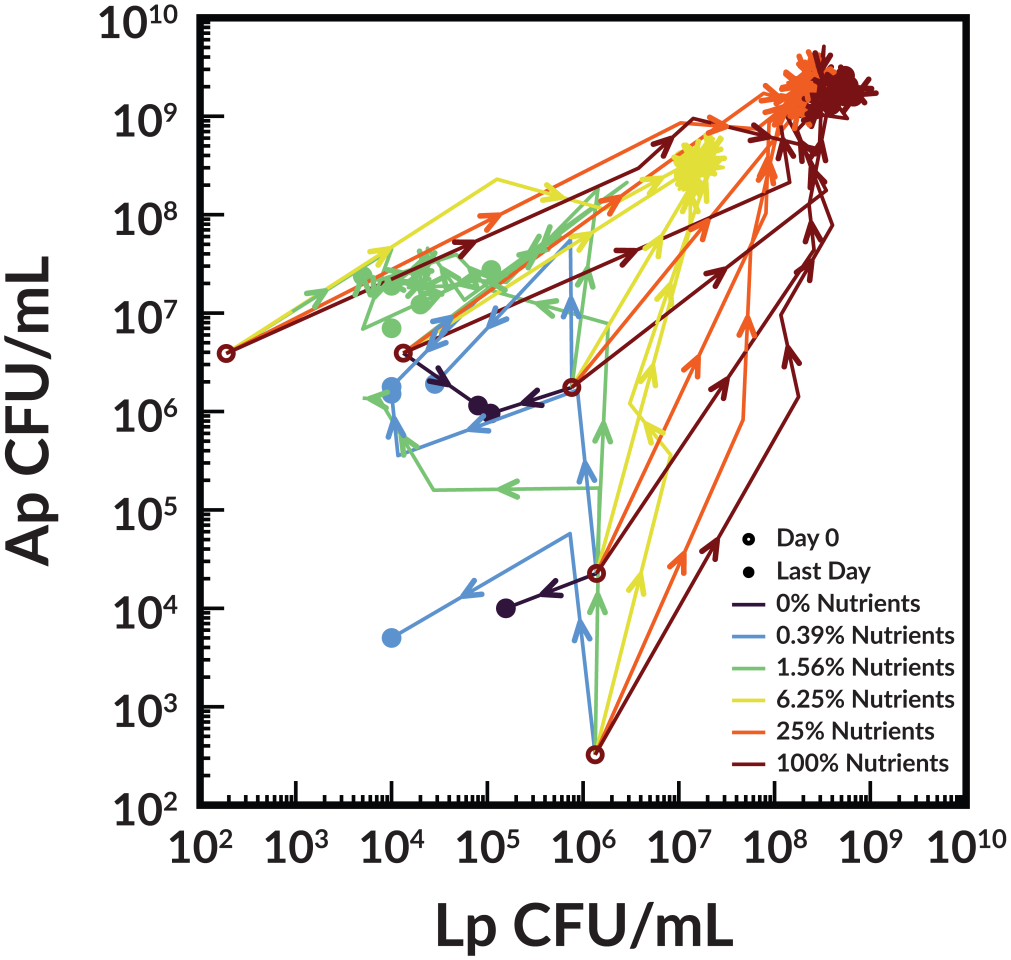
Co-culture stabilizes community across resource levels. 7-day serial passaging. *L. plantarum* and *A. pasteurianus* both invade when rare across a range of nutrient concentrations down to 1/16th full CDM. Open circles indicate inocula. Closed circles indicate end points at day 7. Means of 4 biological replicates.

### Co-culture reshapes nutrient colimitation

Whether two resources are essential or substitutable is determined at the edges of the gradient where one resource is absent.

Along the zero-resource margins, *L. plantarum* fails to grow on carbon alone or on amino acids alone, while *A. pasteurianus* grows on either (Table 2). The two resources are therefore essential for *L. plantarum* and substitutable for *A. pasteurianus*, with no difference in co-culture (Table 2).

**Table 2.** Best net growth 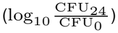 anywhere along each zero-resource margin. Positive values indicate net growth.

| **Condition** | **Growth on carbon** |  | **Growth on amino acids** |  | **Resource class** |
|---|---|---|---|---|---|
| *L. plantarum* monoculture | −0.63 | no | −0.29 | no | essential |
| *A. pasteurianus* monoculture | +1.24 | yes | +1.43 | yes | substitutable |
| *L. plantarum* in co-culture | −0.75 | no | −0.10 | no | essential |
| *A. pasteurianus* in co-culture | +1.88 | yes | +1.88 | yes | substitutable |

How limitation is shared between the resources is called colimitation and is a local property that varies from point to point across the 2*D* gradient (Supplementary Note 1) (57). We examined how colimitation changed the yield between co-culture and monoculture by fitting a growth model where the exponent *q* interpolates continuously between Liebig’s law of the minimum (essentiality) and a weighted sum of Monod growth functions (substitutability) via the power mean (57) (Supplementary Note 1).

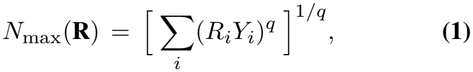

where *R*_*i*_ is the supply of resource *i, Y*_*i*_ its yield coefficient, and *q* an interaction parameter (Supplementary Note 1). *L. plantarum* moved from *q* = −12 in monoculture to *q* = +0.32 in co-culture, indicative of a decrease in essentiality with co-culture. However, the resource margins did not move, meaning the resources are still essential. Calculating the limitation coefficient across the 2*D* gradient (from 0.39% to 100%), we found that *L. plantarum* is minimally colimited in just 13% of the resource gradient for monoculture but substantially colimited over 93% of the gradient in co-culture. Geometrically, the zero-net-growth isocline transitions from a right-angled corner in monoculture to a smooth sweep in co-culture (Fig. 2A,E).

Co-culture also changed colimitation for *A. pasteurianus*. While carbon and amino acids were substitutable for *A. pasteurianus* growth, there was still an increase in colimitation between mono- and co-culture, going from 40% of the gradient to 60% (Fig. 4). Thus, co-culture does not alter which resources the bacteria require but how strictly they require them at once, which is to say that the resource class is fixed while the degree of colimitation changes.

**Fig. 4.**
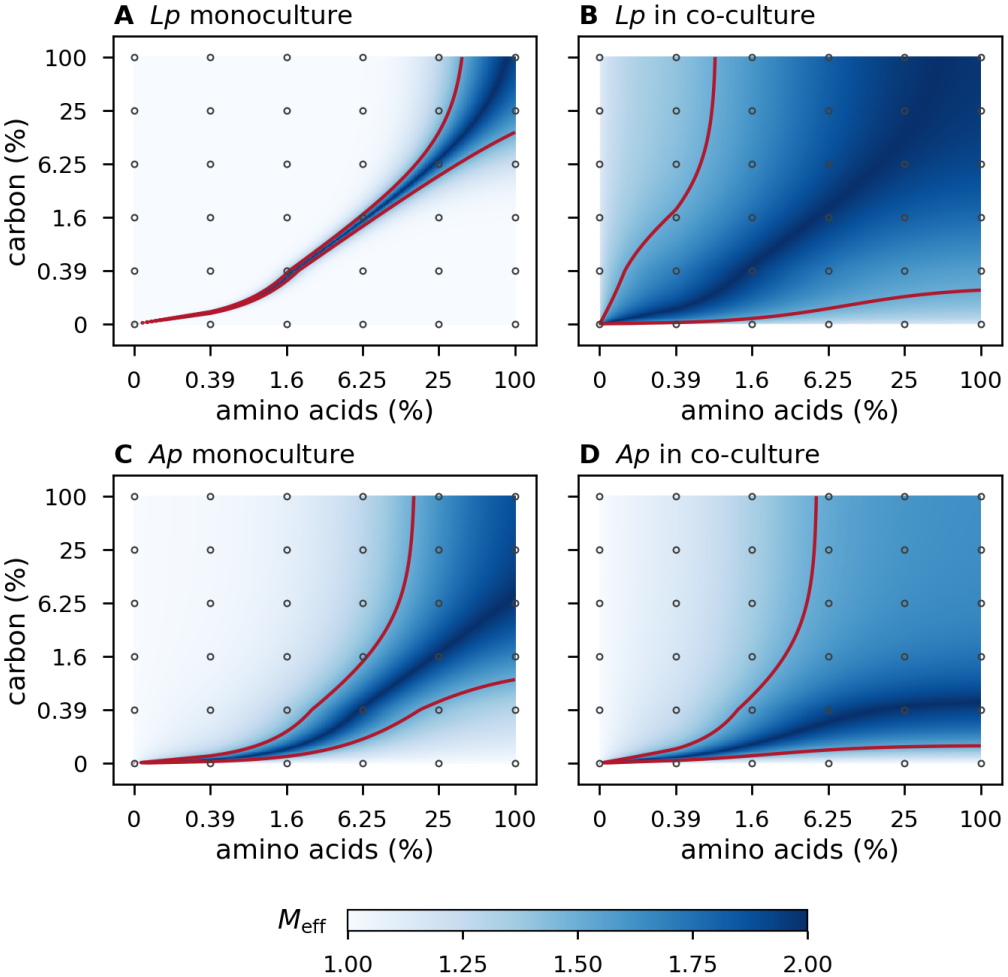
Colimitation over the resource plane. *M*_eff_ (calculated from Supplementary Note 1, Eq. (S12)) for *L. plantarum* **(A, B)** and *A. pasteurianus* **(C, D)**, in monoculture **(A, C)** and in co-culture **(B, D)**. Concentrations are percent of full CDM. Circles mark measurements; red line denotes 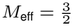.

### *L. plantarum* undergoes transcriptional rewiring in co–culture

To quantify the physiological differences underlying the substantial ecological changes in co-culture versus monoculture, we took a transcriptomic approach by RNA-seq over a 48 h time course of growth, focusing on *L. plantarum* because it had the most distinct niche shift. The monocultures followed a single trajectory over time in the first two dimensions of a principal component analysis (PCA) space (Fig. 5A). To test whether adding nutrients could produce a different transcriptional trajectory, we compared monoculture in full CDM versus 12.5% CDM. Both monoculture transcriptomes followed a similar trajectory (Fig. 5A) with a time delay for the 12.5% CDM, indicating a small effect of the starting nutrients and a reproducible transcriptome based on the phase of the culture.

**Fig. 5.**
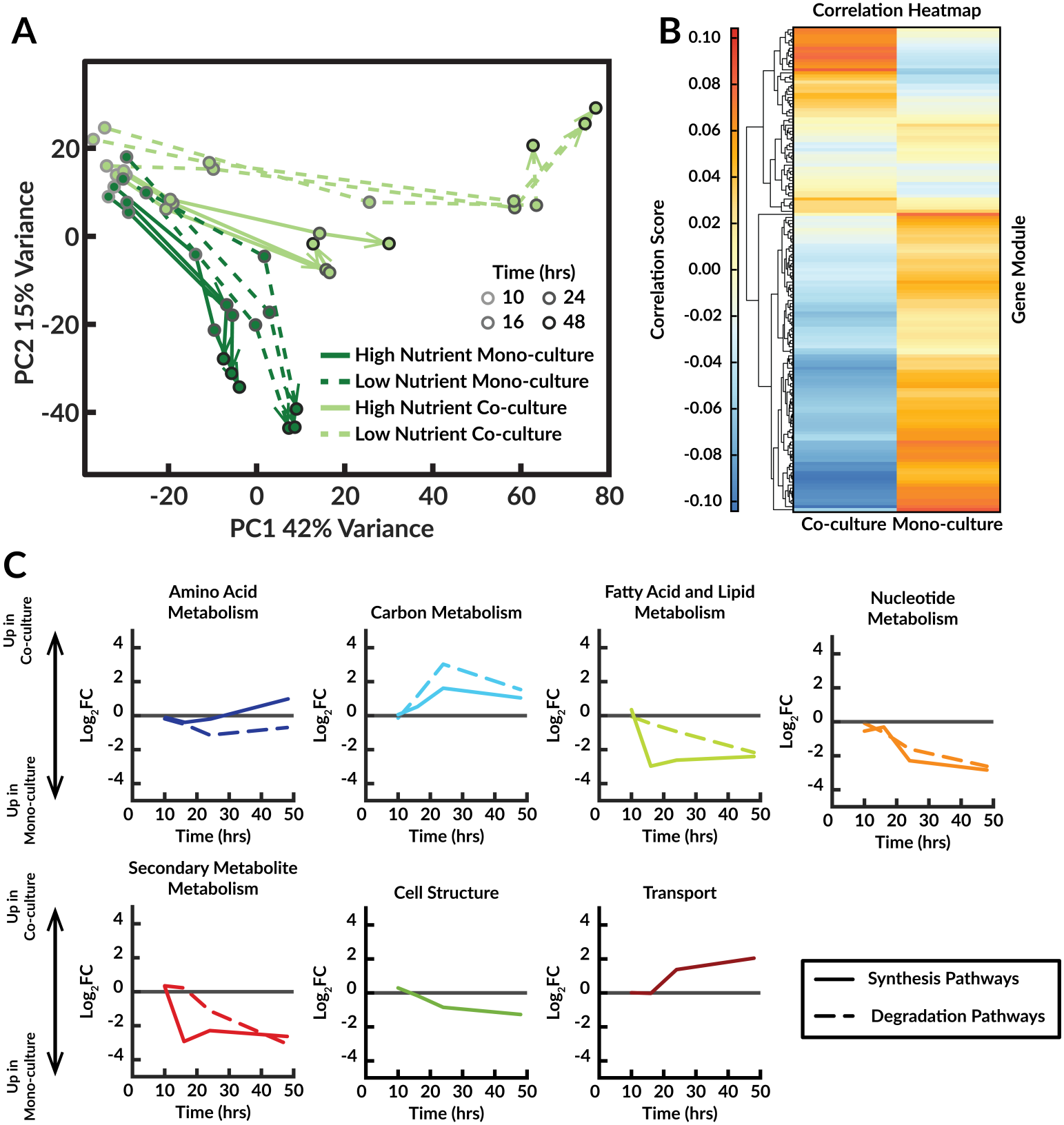
Co-cultured *L. plantarum* cells display a different transcriptomic profile compared to cells that are monocultured regardless of nutrient availability. (A) PCA of RNA samples clusters monocultured and co-culture separately regardless of the nutrient level. Size of point corresponds to the OD of the sample collected. Line connects samples from the same culture over time. (B) Weighted correlation network analysis (WGCNA) heatmap displaying differences in each gene cluster between co-cultured and monocultured *L. plantarum*. Correlation score depicts how correlated the gene module expression is with the sample. Data from all samples labeled co-culture and monoculture were used to compare differences in gene module expression. (C) Pathway Tools (ver. 29.5), a bioinformatic software that identifies pathways based on the genome, revealed that differentially expressed genes belonged to a vast number of metabolic and cell physiology pathways. Positive values indicate higher expression in co-culture and negative values indicate higher expression in monoculture.

We next examined the transcriptomes of co-cultured *L. plantarum* cells, with the null expectation that crossfeeding should provide additional nutrients that affect the timing of the trajectory but not the overall path. The co-cultures diverged from the monocultures even at the earliest time points (Fig. 5A), with further divergence at later time points. The largest separation between monocultures and co-cultures occurred at later time points in 12.5% CDM (Fig. 5A), indicating that the transcriptional response was not reproduced by changing the concentration of the supplied nutrients, consistent with a physiological response to co-culture. We note that while most differentially regulated pathways showed differential expression between monoculture and co-culture regardless of nutrient concentration (Fig. S9, S10), some pathways responded to different nutrient levels, potentially reflecting changes in nutrient utilization as resources are depleted (Fig. S9, S10).

To determine which transcriptional pathways drove the separation, we used weighted correlation network analysis (WGCNA) with a minimum cluster size of 5 genes, which is similar to the size of an operon (Fig. 5B, S11). We found 157 distinct clusters and massive transcriptional rewiring throughout the genome, with 1535 genes showing a greater than 1.5 *log*_2_-fold change between mono and co-culture across 48 h (Fig. S12A). Functional annotation of the differentially expressed genes revealed that a majority of KEGG categories were represented, indicating broad physiological changes (Fig. S12B). 141 of the genes have a KEGG annotation of ‘genetic information processing’, consistent with a regulatory basis for the broad transcriptional rewiring (Fig. S12B). 60 of these regulatory genes were differentially expressed at 24 h and 117 were differentially expressed at 48 h, (Fig. S12B). Gene ontology (GO) analysis showed that over 28 broad pathways were differentially expressed (Fig. 5C). Monoculture displayed increased expression of carbon metabolism genes, particularly in central metabolism (Fig. 5C). Genes involved in producing the ubiquitous quorum sensing molecule auto-inducer 2 (58), *luxS* and *mtnM*, were also up-regulated. In co-culture, we observed an increase in lipid metabolism and the related pentose phosphate pathway expression, which regenerates NADPH, potentially indicating that the co-cultured cells use an alternative carbon source to the glucose, lactate, and acetate supplied in the CDM.

## Discussion

### Stability of recurrent microbial communities

Competition has frequently been cited as the dominant ecological process defining relative abundances in microbial communities (22). However, the communities in many studies are isolated on growth media that selects for similar metabolisms and fast growth, thus promoting the observation of competition (59). Recurrent communities might be different. Generic competitive communities can be stabilized by crossfeeding (38), and increased cooperation has been observed in a metal working fluid (MWF) community of 4 species (60). Recurrent communities of lactic acid and acetic acid bacteria are ubiquitous in food fermentations and fruit fly guts (2, 41, 61). Here we examined a low-diversity community of *L. plantarum* and *A. pasteurianus* isolated from a long-term captive fly population and found cooperation and broad physiological adaptation between the species.

Quantification of the nutritional niche of each species revealed broad overlap, yet co-culture expanded the range of nutrient conditions supporting positive growth (Fig. 2). *L. plantarum* growth was promoted in co-culture even when nutrients were abundant, whereas benefits to *A. pasteurianus* were concentrated at low nutrient supply (Fig. S8). Consistent with the context dependence of nutritional interactions (26, 27, 62, 63), total community growth became subadditive at high nutrient supply. This is also consistent with the MWF community (60), where interactions became positive under toxicity and turned competitive when nutrients were added, similar to interactions in a soil community (26). It is unclear why *A. pasteurianus* is inhibited at high carbon even in co-culture with *L. plantarum*, which can draw down the additional carbon. Regardless, the type of ecological interaction depends on the nutritional environment, whereas the physiological interaction is consistent across different nutritional conditions (Fig. **??**).

A likely explanation for the increased yield is crossfeeding interactions. Crossfeeding interactions between fermenters and oxidizers of short chain fatty acids have been noted across many different environments (25, 31, 38). Whereas previous studies examined niche expansion via crossfeeding across many different carbon sources (25), here we examined the interactions as a function of nutrient abundance, observing that interactions in co-culture also expand the niche across nutrient gradients.

While positive interactions in Lotka–Volterra systems are traditionally viewed as decreasing stability, newer theory based on consumer-resource models indicates that reciprocal crossfeeding aids stability (56, 64). Reciprocal exchange of lactate and amino acids has been shown for *L. plantarum* and the closely related *A. pomorum* (44, 65). *Levilactobacillus brevis* and *A. fabarum* also crossfeed and influence fly fitness (43). We observed the mutual growth of *A. pasteurianus* and *L. plantarum* in each other’s conditioned media as well as complementary auxotrophies (Fig. S4, S1), pointing to similar two-way exchange. Additionally, we found that supplying the crossfed nutrients in excess causes subadditivity in spite of stable coexistence (Fig. 3). Superadditivity and stability are therefore separable here, with superadditivity depending on nutrient supply and the stability robust to it.

### Fundamental shift in the consumer-resource function in co-culture

Consumer-resource functions are used to model growth in microbial communities, with the premise that if the growth response of each organism to different levels of each resource can be quantified, then the growth of each species in the community can be quantitatively predicted across nutrient conditions (21). Our results show empirically that even for a simple community of two species on a gradient of two resources, the growth function of each species changes in co-culture (Fig. S8), providing a fundamental complication to the assumptions of the model. Future applications of consumer-resource models to recurrent communities must account for this complication. For instance, models that account for context-dependent growth (31, 32), simplify underlying assumptions (33), and make predictions of epistatic interactions (66) can all help meet this challenge. However, our results suggest fundamental limitations to the model predictions. Observations in this recurrent community may be different from synthetic communities in part because the organisms are evolutionarily adapted to one another (67, 68).

### Colimitation increases in co-culture

Colimitation has been examined in detail for *E. coli* with derivation of new theoretical tools (57) that can be applied to co-culture communities. We applied these tools to examine the *L. plantarum*– *A. pasteurianus* community. Co-culture switched *L. plantarum*’s growth on the 2*D* carbon-amino acid gradient from strictly essential, *q* = −12.00, to partially substitutable in the interior of the gradient *q* = +0.32, despite remaining essential at the margins (Table 2). Because the overall yield increased for both species, one possibility is that crossfeeding creates additional supply of the limiting resource, pushing the supply closer to the balance where both resources are equally limiting. Alternatively, the partner might draw down whichever resource is in excess to reach the balance. Simultaneous draw down of an inhibitor could also achieve this. For *A. pasteurianus*, carbon and amino acids were substitutable in both conditions, yet there was still significant increase in colimitation over the 2*D* resource space, albeit less than *L. plantarum*. We therefore expect interactions to broaden colimitation mainly in the partner with the stricter requirements.

### Physiological response to co-culture is robust to nutrient levels

While previous studies have quantified the context-dependence of ecological interactions (25–27), the physiological basis of ecological responses is not as well understood. We found that *L. plantarum* undergoes a genome-wide transcriptional response to co-culture with *A. pasteurianus*. This response accompanied increased growth yield and was apparent regardless of the nutrient levels tested. Although community growth was subadditive at high nutrient supply, the transcriptional trajectory remained distinct from that of monocultures and shared features with co-cultures at low nutrient supply. Changing the supplied nutrient concentrations had little effect compared to co-culture. These findings indicate that the ecological interactions inferred from total community yield do not fully capture the physiological response of individual organisms to association. High nutrient supply may therefore obscure growth benefits despite a substantial physiological response. Our previous studies showed a distinct response to antibiotics in co-culture (69), which suggests the physiological effects of co-culture could have meaningful consequences, for instance in medically-relevant settings such as the gut or wounds. The accompanying changes in growth and gene expression provide a basis for investigating how active physiological plasticity mechanisms contribute to the interactions underlying stable ecological coexistence.

## Conclusion

This work provides an experimental model for investigating how stable, recurrent gut fermentation communities form and persist. The shared occurrence of lactic acid and acetic acid bacteria across many settings makes this simple community a useful model for dissecting interactions that support persistence, with relevance to animal health, antibiotics, and the production of robust starter cultures for food fermentations. Overall, our results indicate that the robust ecological stability of recurrent communities may emerge from active physiological regulation rather than passive nutrient competition.

## Materials and Methods

### A. Bacterial strains and growth conditions

*L. plantarum* and *A. pasteurianus* were used for all experimental procedures. Both species were isolated from *Drosophila melanogaster* from the Gibbs lab (54) by plating macerated flies on MRS (De Man, Rogosa, and Sharpe) and MYPL (mannitol, yeast extract peptone, and lactate) agar plates. Both species were grown at 30°C in both liquid and on plates. Kinetic growth experiments were performed in chemically defined media (CDM) supplemented with acetate (A) and lactic acid (L) (CDMAL; called CDM in the text) (53). To ensure growth in CDM, bacteria were passaged from overnight cultures over the course of three days from, MRS for *L. plantarum* or MYPL for *A. pasteurianus*, to a 1:1 mixture of CDM and MRS/MYPL, and then into CDMAL.

The amounts of each species in co-culture experiments were determined by spotting the bacterial culture on MRS agar and MYPL agar supplemented with 10 µg ml^-1^ chloramphenicol and counting colony forming units (CFU).

### B. Growth assays on plate reader

#### B.1. General setup and parameters

All growth assays were conducted in clear flat bottom 96-well microplates (Corning 3370) in a volume of 200 µl. Microplates were incubated in temperature-controlled plate readers (Epoch 2 or Synergy H1, BioTeK) at 30°C for 48 h with constant shaking at 425 cycles per minute (cpm) (3 mm radius). Measurements were taken every 5 minutes at 600 nm wavelength (OD_600_). Cultures were started with an inoculum of OD_600_ 0.01. After inoculation, plates were sealed with a Breathe-Easy sealing membrane (Sigma-Aldrich). To ensure sufficient aeration for *A. pasteurianus*, an off-center hole was punctured in the membrane over each well. All experiments were conducted with at least 3 biological replicates (different starting cultures on different days) and 2 technical replicates (same starting culture on the same day in different wells of the plate).

Growth data is smoothed with a rolling average using a 5 time point window. To decrease the influence of noise growth rate is calculated as ΔlnOD/Δt using rolling average smoothed data and change in time of hour every five minutes. Additionally, growth rate calculations start at 5 h into growth and data is set to be a minimum of 0.01. The maximum is then found and 5 points including the maximum are averaged.

#### B.2. Monoculturing L. plantarum and A. pasteurianus with single media component dropouts

To investigate the growth dynamics of each species, *L. plantarum* and *A. pasteurianus* were monocultured in CDM with varying levels of one of the following: carbon, amino acids, Wolfe’s vitamin, Wolfe’s mineral or metal solutions. Seven dilution levels were tested by performing a two fold serial dilution, yielding a range of 100% to 3.125% of the initial amount. Growth in media containing none of each component was also tested.

#### B.3. Mono- and co-culturing L. plantarum and A. pasteurianus under nutrient limitation

To investigate limitation of *L. plantarum* and *A. pasteurianus* a 2*D* gradient of carbon versus amino acids was investigated. This was done for both monocultures and co-culture of the two species in a six by six grid of a 96 well plate. Both 2-fold dilutions and 4-fold dilutions were done on both carbon and casamino acids, creating a range of 100% to 0.39% of the starting component. A dilution of each nutrient into a media containing none of the other component was also done.

#### B.4. Conditioned media

To verify the metabolic compatibility of *L. plantarum* and *A. pasteurianus*, the two species were grown in media conditioned by the other. *L. plantarum* or *A. pasteurianus* was grown in CDMAL overnight and the cells were removed to generate conditioned cell free media. To ensure growth in the conditioned media was not inhibited by changes in the pH, the pH was adjusted to 6.5.

### C. CFU counting

#### C.1. General setup and parameters

To determine the CFU of cultures spot plating was performed. Briefly, a BenchSmart™ 96 (Rainin by Mettler Toledo) was utilized to aspirate and dispense 2 µl of diluted culture from each well of a 96-well microplate onto MRS agar or MYPL agar plates supplemented with 10 µg ml^-1^ chloramphenicol. Plates were incubated at 30°C for 48 h. A picture of each plate was taken using a cell phone and colonies were counted using the Count on it ImageJ plugin (70, 71). Spots were excluded from CFU/ml calculations if they contained more than 40 colonies or could not be counted due to overgrowth. All dilutions from a single well were used to calculate the average CFU from that well. All conditions were tested in at least biological quadruplicate.

To dilute the whole plate for CFU counting, bacterial cultures were diluted ten fold in a microplate with sterile PBS buffer. Mixing was performed by repeatedly (10x) aspirating and dispensing the mixture using a BenchSmart™ 96. Tips were washed in between dilutions by repeatedly aspirating and dispensing 70% (v/v) ethanol and then PBS.

To determine the starting inoculum, bacterial cultures were diluted in a 10-fold dilution series using a multichannel pipet (Rainin, Mettler Toledo) in a 96 well plate.

#### C.2. Invasion experiment

To investigate if *L. plantarum* and *A. pasteurianus* are able to invade when rare measured CFU over the course of seven days with daily passaging into fresh media. Co-cultures with different starting ratios of the two bacteria, including monocultures, were set up in a 96 deep well plate (Plate information) in CDMAL. The starting inoculum ranged from a ratio of 90:10 to 99.999:0.001. The deep well plate was covered with a sterile lid and incubated in a Multitron Pro (INFORS HT) at 30°C, 600 rpm and 70% humidity. After 24 h the cultures were sampled for CFU and cultures were passaged 1:100 in fresh CDMAL in a new deep well plate using the BenchSmart™ 96.

#### C.3. Determining growth dynamics and community composition under high and low nutrients

Growth dynamics and community composition of co-culture and monocultures at different nutrient levels was determined using CFU counting. Cells were inoculated in either full CDM or media containing 12.5% of carbon and amino acids in test tubes. Samples were taken at 0 h, 5 h, 10 h and 24 h.

#### C.4. Co-culturing L. plantarum and A. pasteurianus under nutrient limitation

To determine the community composition of co-culture as compared to monoculture across a range of nutrients we used CFU counting. Cells were inoculated in media containing 4-fold dilutions of carbon and casamino acids in a deep well plate and incubated for 24 h in a Multitron Pro (INFORS HT) at 30°C, 600 rpm and 70% humidity. Whole plate dilutions were done from a 10^-1^ dilution to 10^-6^ dilution and were plated to count CFU.

To investigate the stability of co-culture under different nutrient conditions, we used a 4-fold dilution series as before and starting inocula as described in the invasion assay. Cultures were passaged daily as described in the invasion assay and plated for CFU as described previously.

### D. RNA sequencing of *L. plantarum* in mono- and co–culture with different nutrient availabilities

RNA-seq was performed to determine the transcriptome of *L. plantarum* in co-culture and at different nutrient levels. Cultures were inoculated with a starting OD of 0.01 in CDMAL at full component levels or 12.5% carbon and casamino acids and either monoculture or co-culture. Samples were spun down and frozen at 10, 16, 24, and 48 h. At each time point enough culture was taken so that there would be about 10^8^ cells. RNA was extracted using Direct-zol-96 RNA Kit (Zymo Research) and the sequencing library was prepared using a Illumina Stranded Total RNA Prep, Ligation w/ RiboZero Plus (sku: 20040525). The libraries were indexed using Illumina RNA UD Indexes SetA, Ligation (sku: 20091655). Sequencing was performed using a Illumina NextSeq 1000/2000 to perform single end reads of 75 bp.

RNA-seq data was de-multiplexed and DESeq2 (72) was used to determine differential expression between samples and to generate the PCA plot. The differential expression between co-cultured cells and monocultured cells was determined by a log_2_FC of > = 1.5 or < = -1.5 and a log_10_p_adj_ of > = 2. Weighted correlation network analysis was performed using the WGCNA package in R (73). After genes were clustered via WGCNA those module assignments were used to predict operons by grouping concurrent genes that had the same module assignment and were on the same strand into predicted operons. All reads assigned to genes in the same predicted operon were summed and the sums were analyzed using DEseq2. Differentially expressed potential operons were identified and genes were extracted from the operons and added to the list of differentially expressed genes. Automatic KO assignment and KEGG mapping were performed using BlastKOALA (KEGG Orthology And Links Annotation) (74) to identify KEGG annotations associated with differentially expressed gene sequences. Pathway tools (BioCyc) (75) was utilized to determine pathways associated with the differentially expressed gene lists.

## ACKNOWLEDGEMENTS

We acknowledge Matteo Sireci, Yu-Pei Tseng and members of the Ludington lab for their critical feedback and support. Funding for this work was provided by NSF CAREER Award IOS-2144342 (WBL), NIH F32AI183748 (RJS), and the Carnegie Science Endowment. This research was supported in part by grant NSF PHY-2309135 and the Gordon and Betty Moore Foundation Grant No. 2919.02 to the Kavli Institute for Theoretical Physics (KITP).

---

**Fig. S1.**
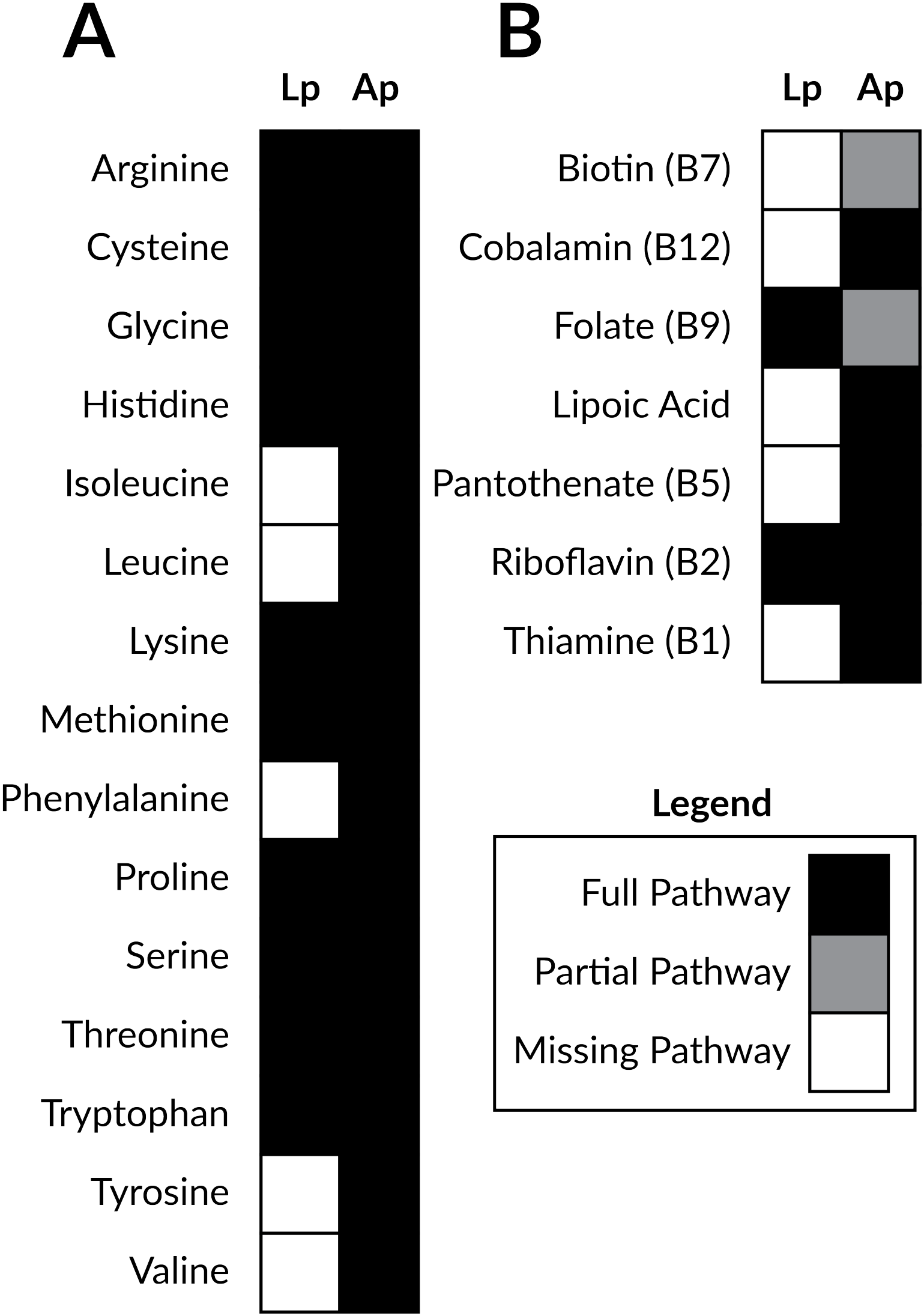
*L. plantarum* is auxotrophic for a number of amino acids (A) and vitamins (B). While *A. pasteurianus* SSB can synthesize all amino acids and has at least partial pathways for all vitamins, *L. plantarum* SSB is incapable of making isoleucine, leucine, phenylalanine, tyrosine, valine, biotin, cobalamin, lipoic acid, pantothenate, and thiamine. Analysis performed using BLASTKOALA online tool (74) from kegg.jp to annotate the genome with KEGG annotations and KEGG Mapper map the pathways. Pathways were marked as full if the KEGG Mapper modules indicated the pathway was full or missing one gene in the pathway, partial pathways had more than one gene missing, and missing pathways had no genes present.

**Fig. S2.**
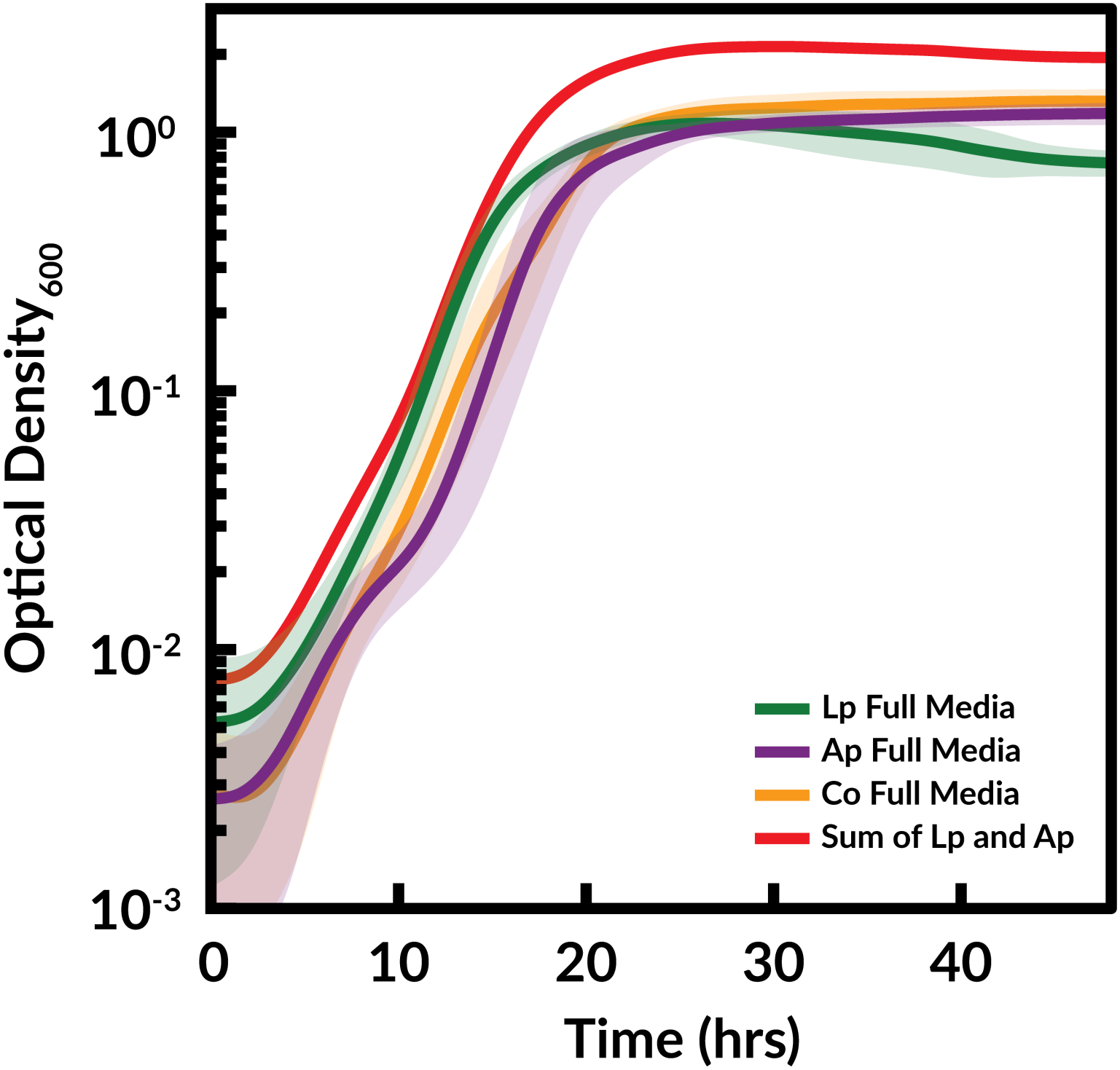
Co-culture growth is subadditive when culture is grown with full nutrients. OD over time at full nutrients shows no improvement in growth for the co-culture. Average of triplicate data for each condition shown with SD shaded region.

**Fig. S3.**
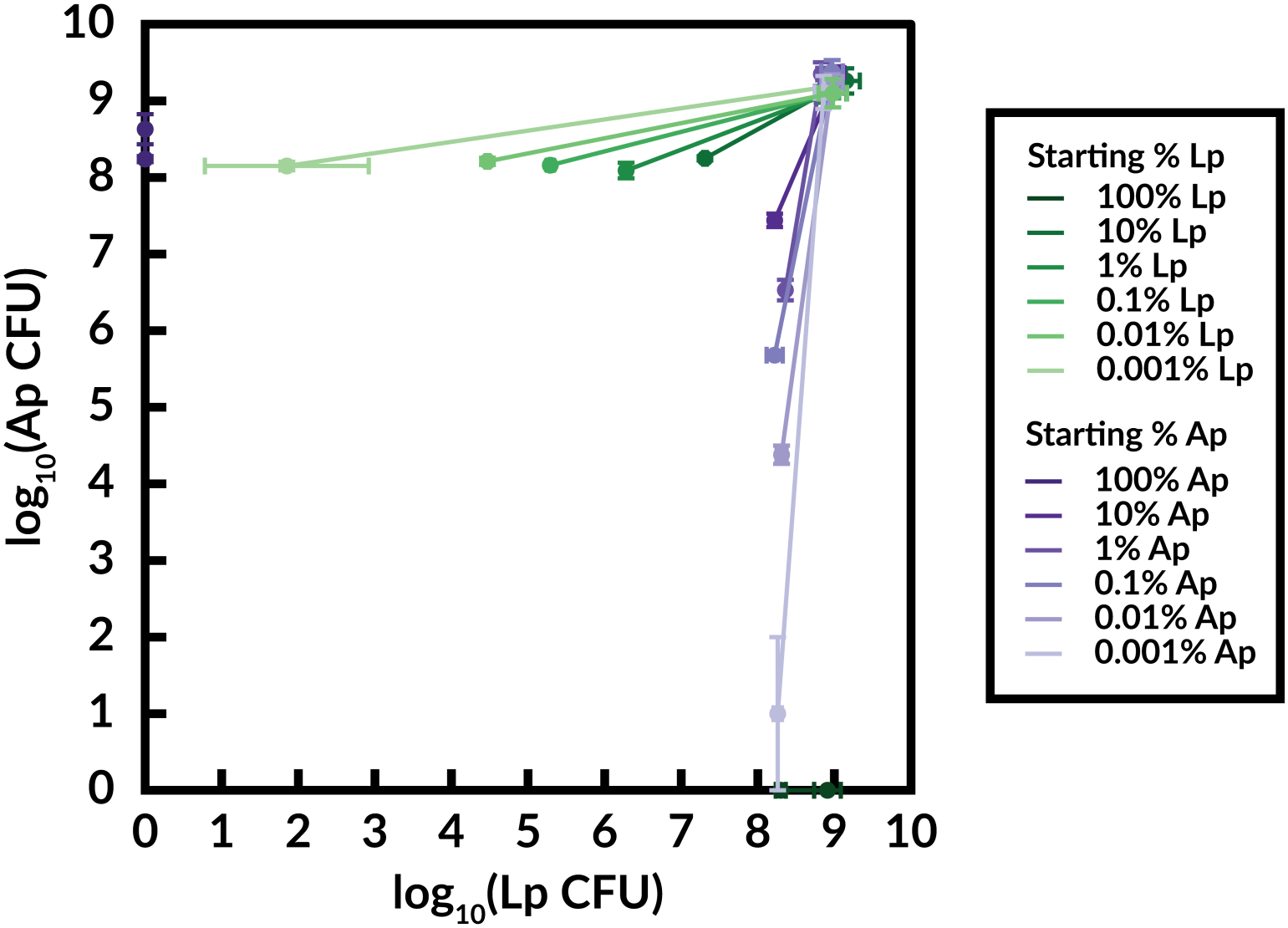
Starting and end points from CFU counts show that both species reach roughly 10^9^ after 7 days regardless of what the starting CFU for the cultures was. Average of the triplicate data shown with SEM.

**Fig. S4.**
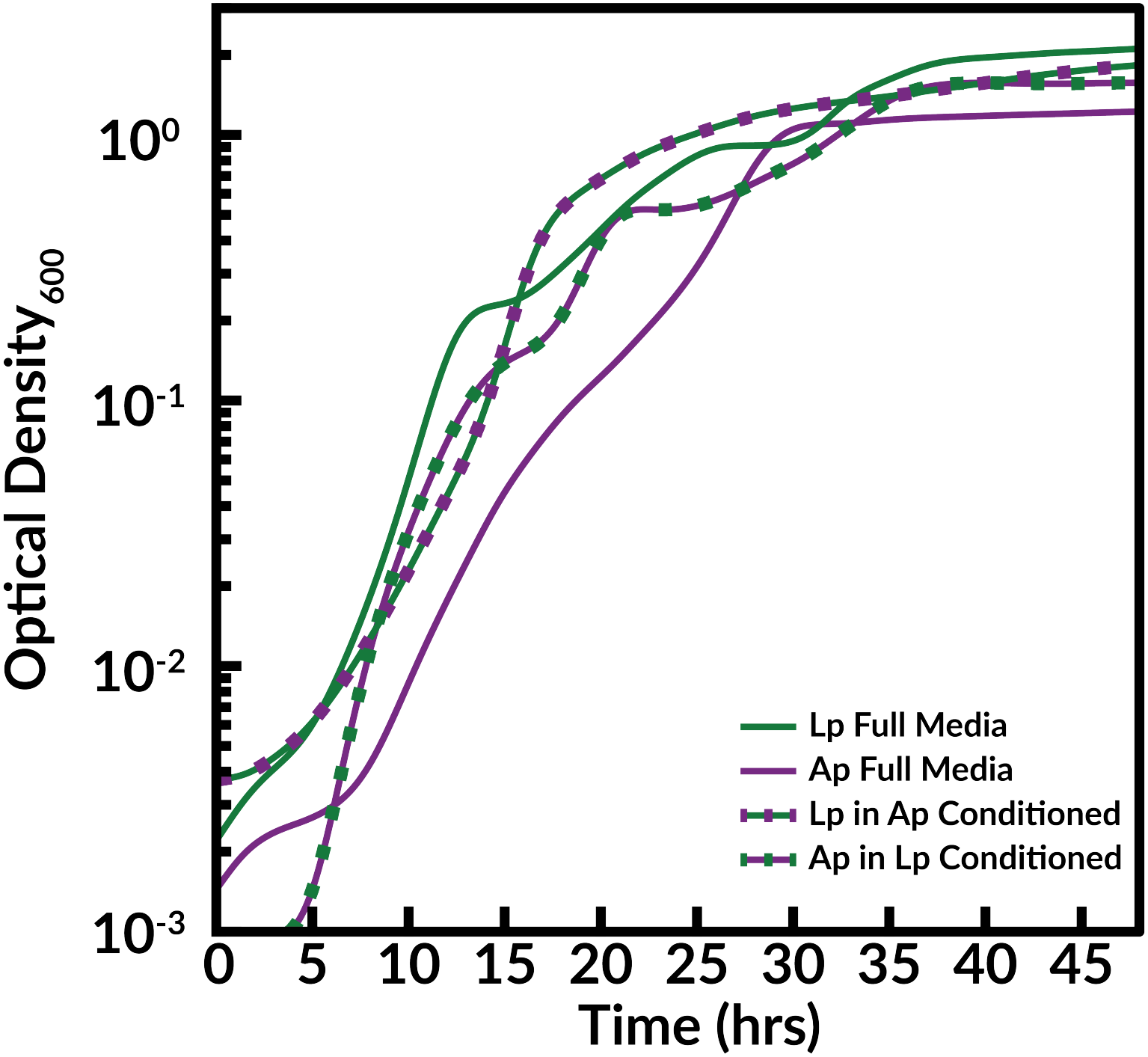
*L. plantarum* and *A. pasteurianus* grow in the overnight conditioned media of the other species. Media from overnight cultures of *L. plantarum* and *A. pasteurianus* grown in CDM were made cell free and pH adjusted to neutral. Representative data shown from averaged technical triplicates, however biological triplicates were performed and maintained the same pattern.

**Fig. S5.**
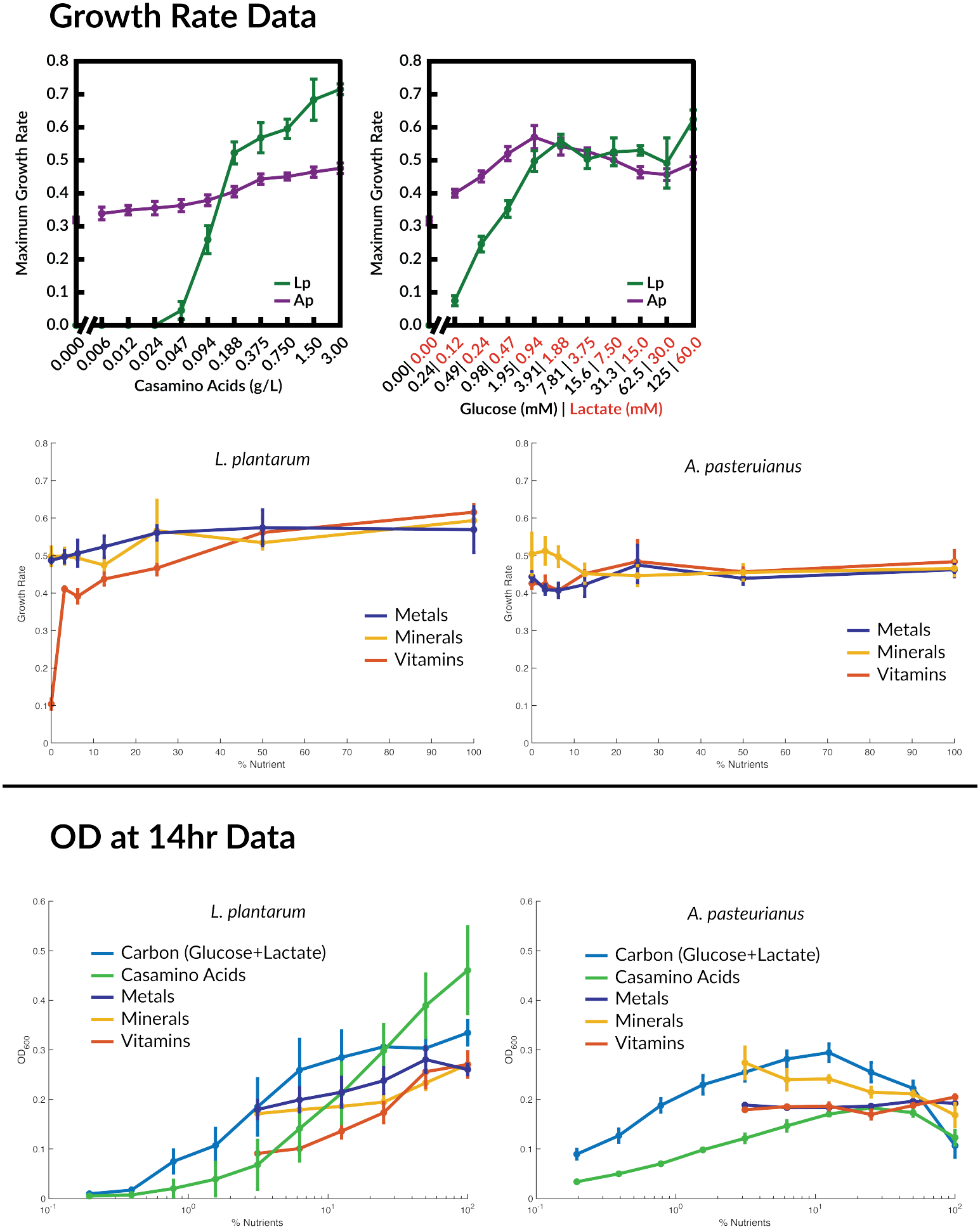
*L. plantarum* and *A. pasteurianus* have different nutritional niches. *L. plantarum*’s growth rate is limited by the concentration of carbon, casamino acids, and vitamins. *A. pasteurianus*’s growth rate Is only mildly affected by the concentration of carbon and amino acids. *L. plantarum*’s yield at 14 h, where growth rate and optical density are most highly correlated, is limited most strongly by carbon, casamino acids, vitamins and is also somewhat limited by metals and minerals. *A. pasteurianus*’s yield is much less limited by nutrient depletion until much lower concentrations for casamino acids and carbon.

**Fig. S6.**
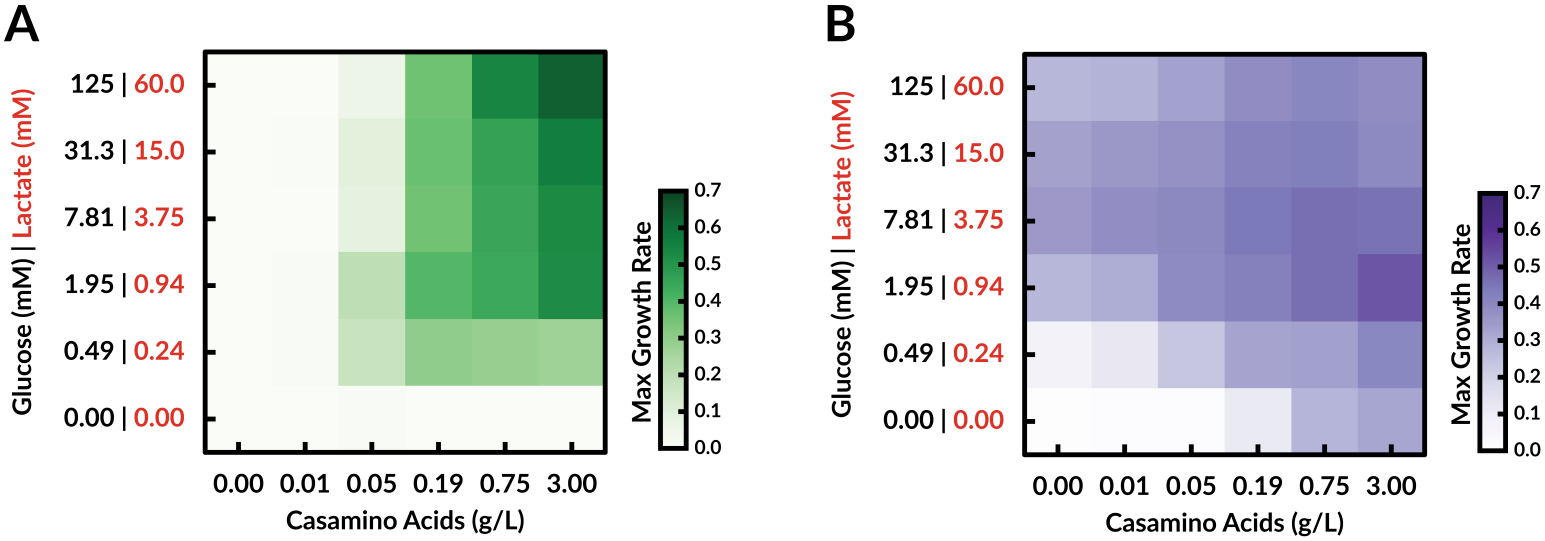
(A) The growth rate of *L. plantarum* is limited by the concentration of both casamino acids and carbon with decreasing casamino acids having a greater impact. (B) *A. pasteurianus* growth rate is minimally impacted by changing concentrations of nutrients. Average of n= 6-12 technical replicates from 3-6 biological replicates.

**Fig. S7.**
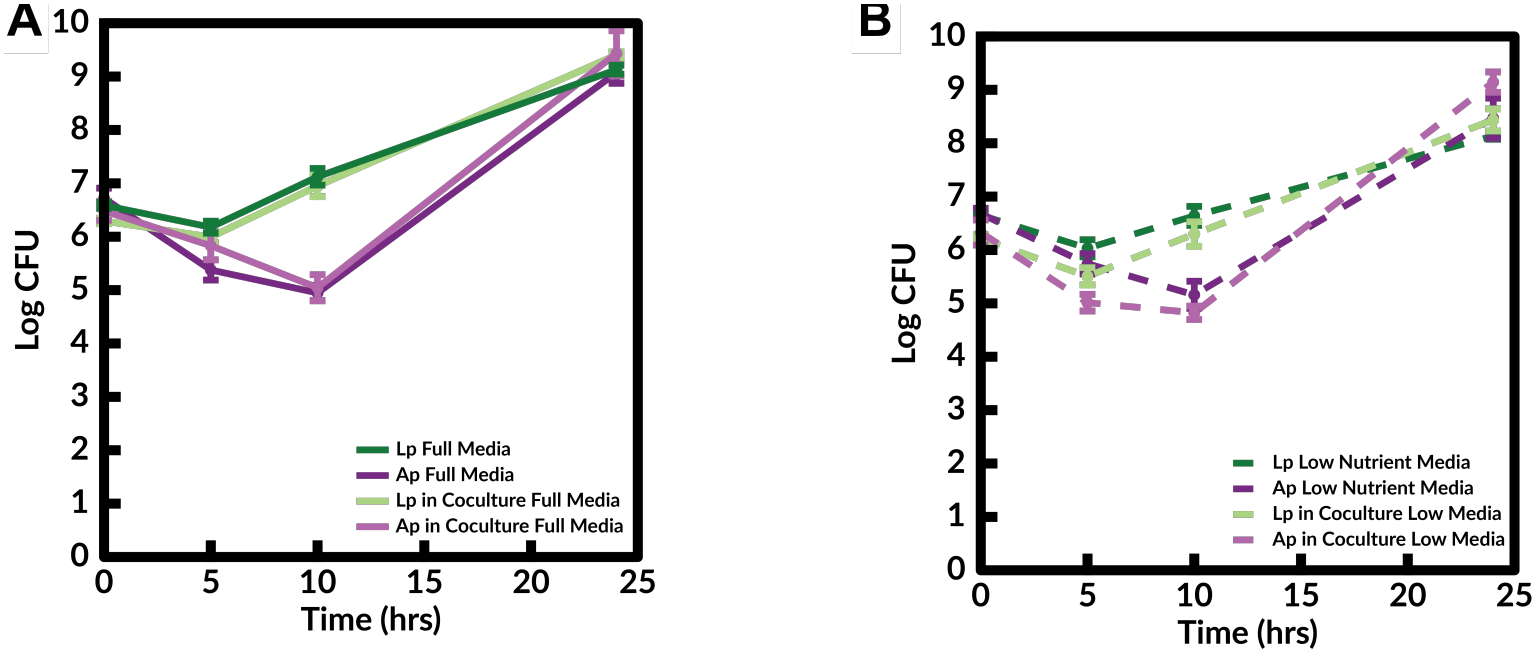
(A) CFU counts over 24 h for *L. plantarum* and *A. pasteurianus* in monoculture vs co-culture in full strength CDM. (B) CFU counts over 24 h for *L. plantarum* and *A. pasteurianus* in monoculture vs co-culture in 12.5% CDM. Average of n= 6-12 technical replicates from 3-6 biological replicates.

**Fig. S8.**
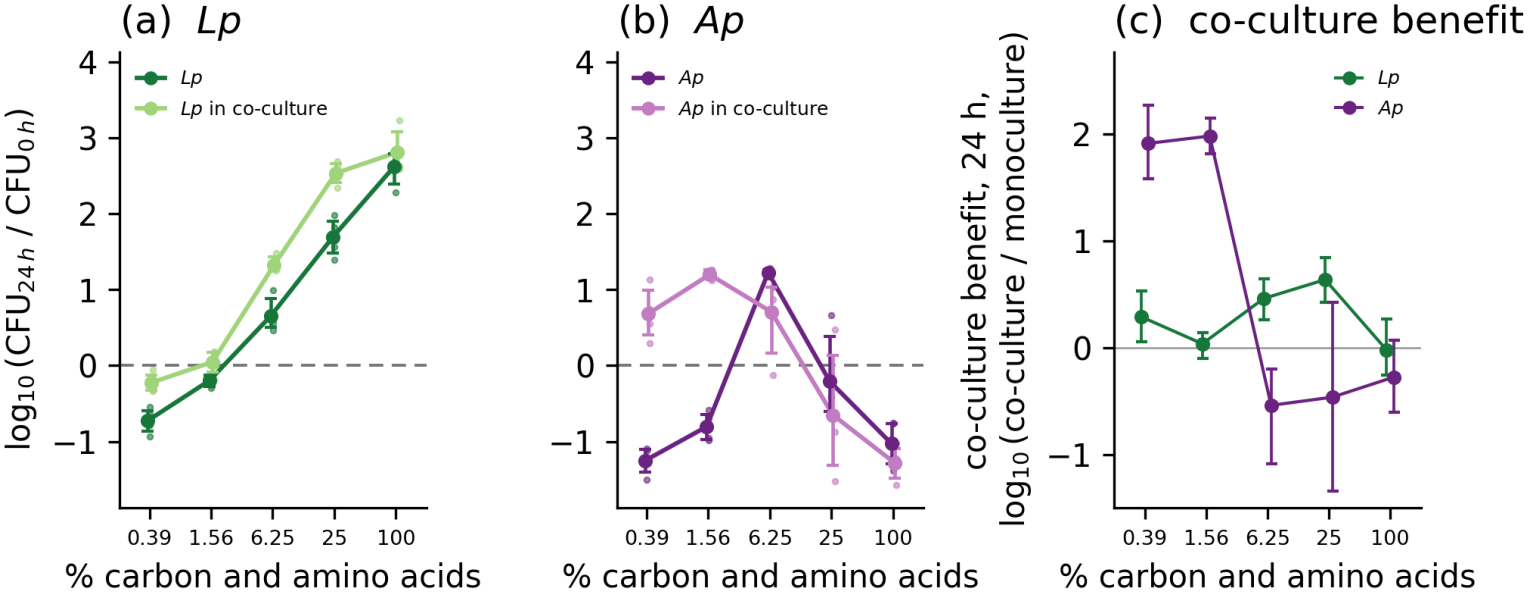
Co-culturing expands both *L. plantarum* and *A. pasteurianus* niches. (A) *L. plantarum* yield is higher overall when in co-culture as compared to monoculture. CFU measurements taken at 24 h. (B) *A. pasteurianus* yield is higher when co-cultured as compared to monocultured at low nutrient levels. Decreases in *A. pasteurianus* CFU at high nutrients are consistent with Fig. 1C and Fig. 2F. (C) Gain in co-culture over monoculture calculated from A and B. All panels show means of 4 biological replicates with 95% CI from 2,000 bootstrap resamples. Small dots are individual replicates.

**Fig. S9.**
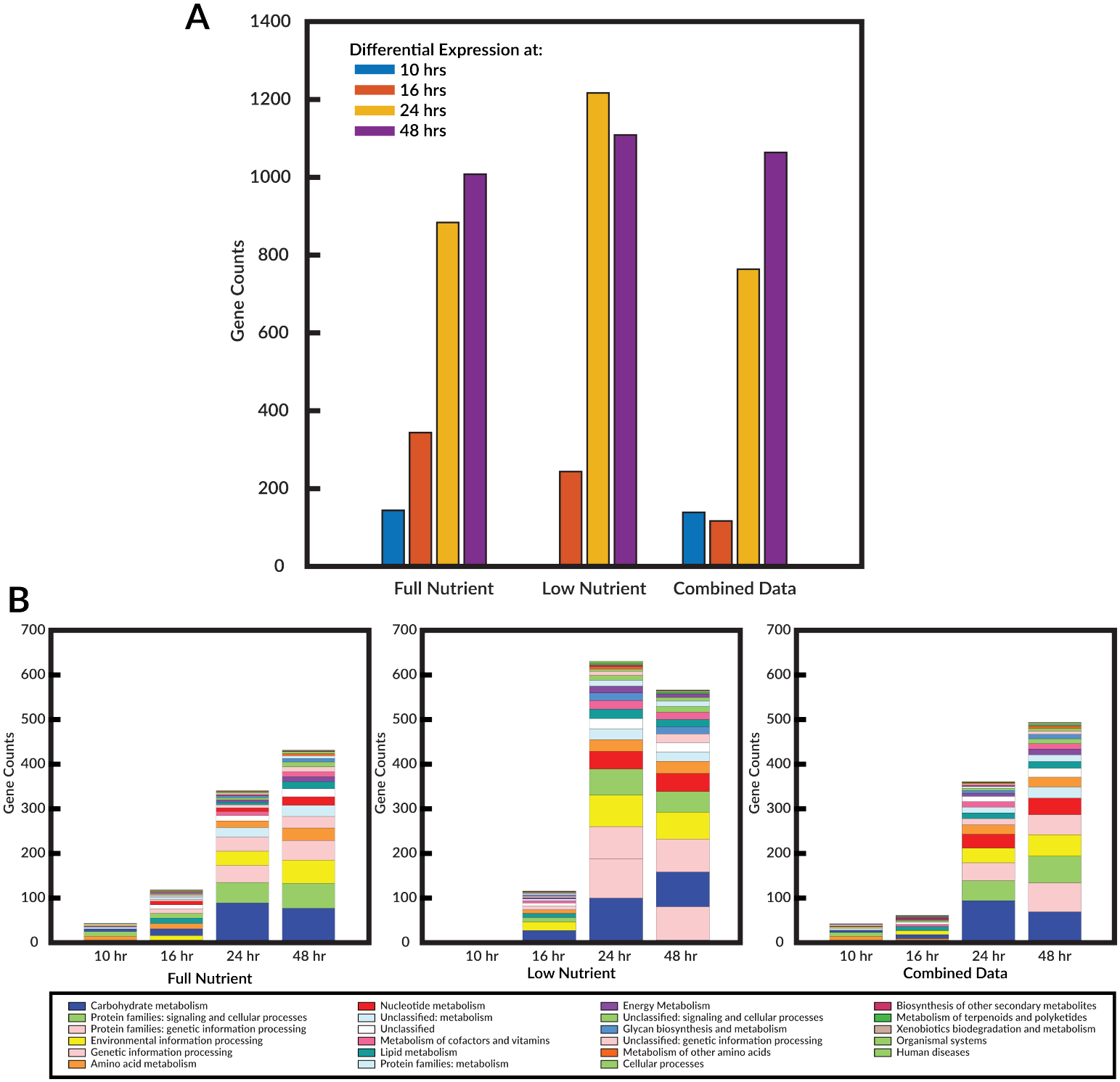
More genes are differentially expressed when *L. plantarum* is grown with low nutrients than with full nutrients. (A) At 24 and 48 h there are more genes differentially expressed at low nutrients than at either full nutrients or when both sets of data are used. No comparison was done at 10 h for low nutrients as monocultured cells did not grow enough after 10 h to collect RNA. (B) Genes that were differentially expressed are distributed across all KEGG functional categories at both nutrient levels with more genes with KEGG annotations being differentially expressed at low nutrients. Genetic information processing related genes (light pink) are a large proportion of the differentially expressed genes at low nutrients. Genes involved in carbohydrate metabolism also represent one of the largest classes of all samples tested.

**Fig. S10.**
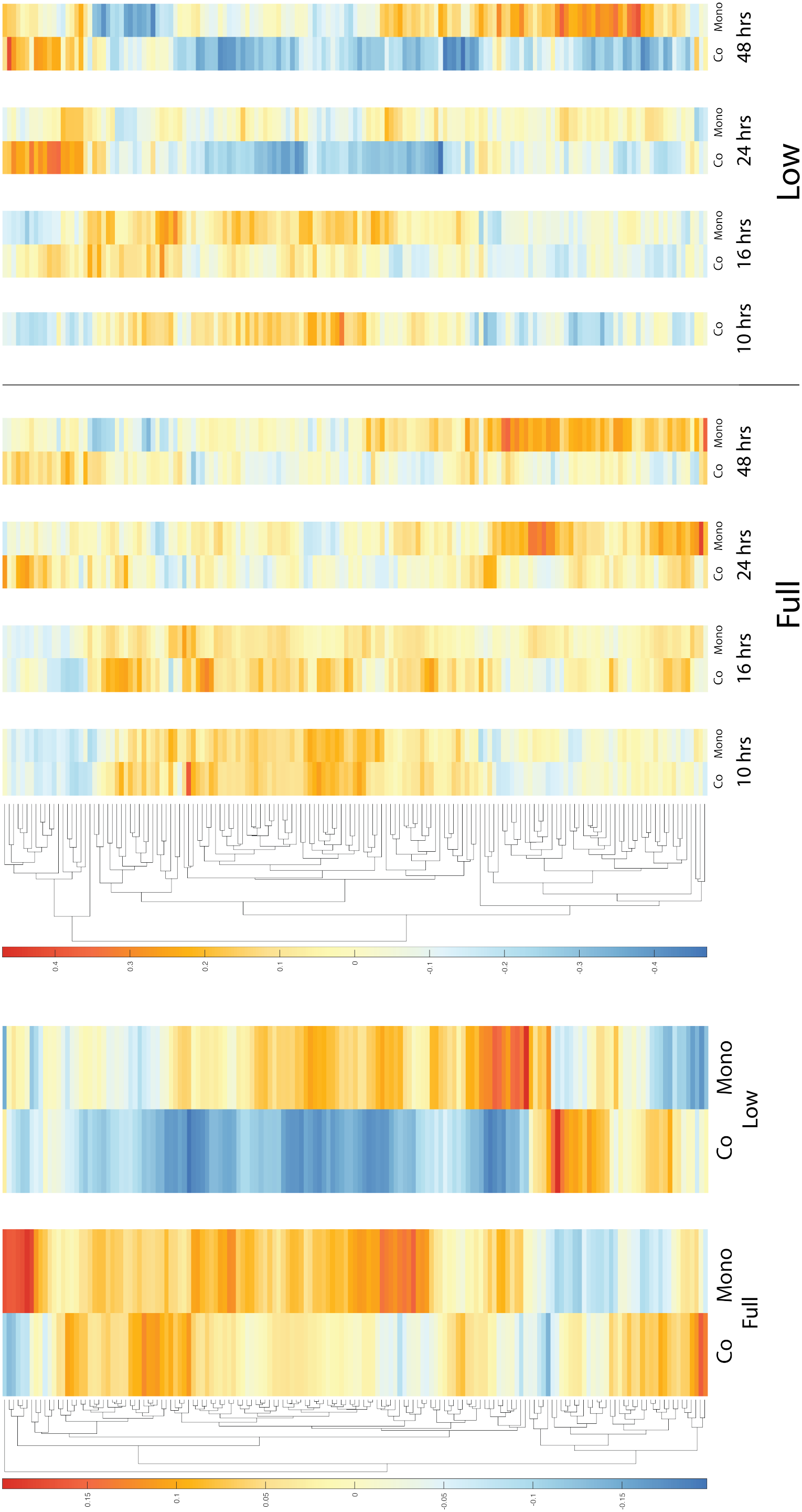
*L. plantarum* cells grown at low nutrients display more differences between mono- and co-cultured cells than cells grown with full nutrients. Regardless of nutrient condition co-cultured *L. plantarum* cells display a different transcriptional profile than monocultured cells. Over time the differences between mono- and co-cultured cells becomes more and more apparent at both nutrient conditions tested.

**Fig. S11.**
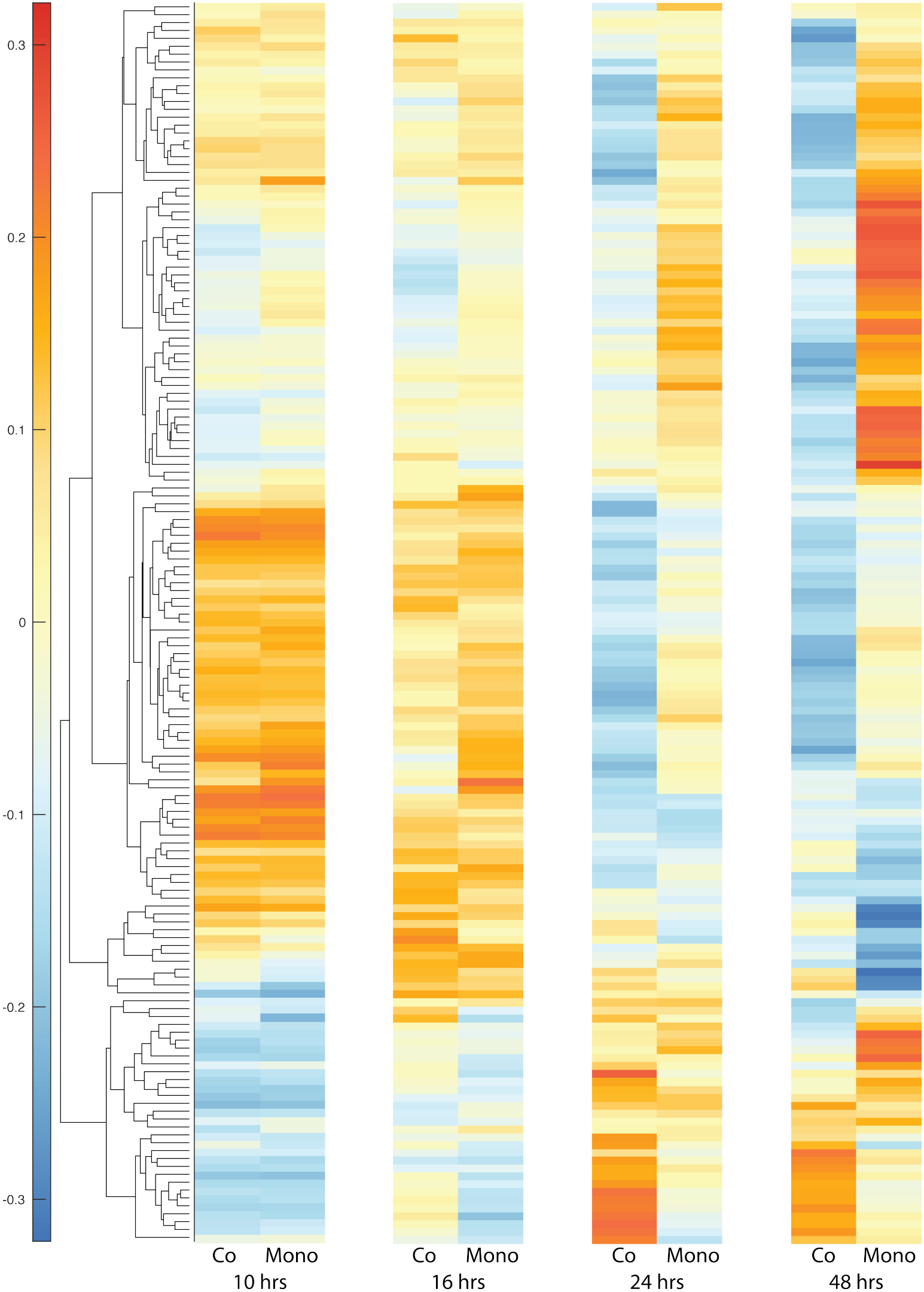
Co-cultured and monocultured *L. plantarum* cells display more divergent transcriptional profiles over time. Co- and monocultured cells display highly similar gene expression profiles at 10 h and begin to diverge at 16 h with more differences at 24 h and 48 h. These data are averaged from cells grown at low nutrients and high nutrients indicating that regardless of nutrient availability co-cultured cells behave differently at the transcriptional level.

**Fig. S12.**
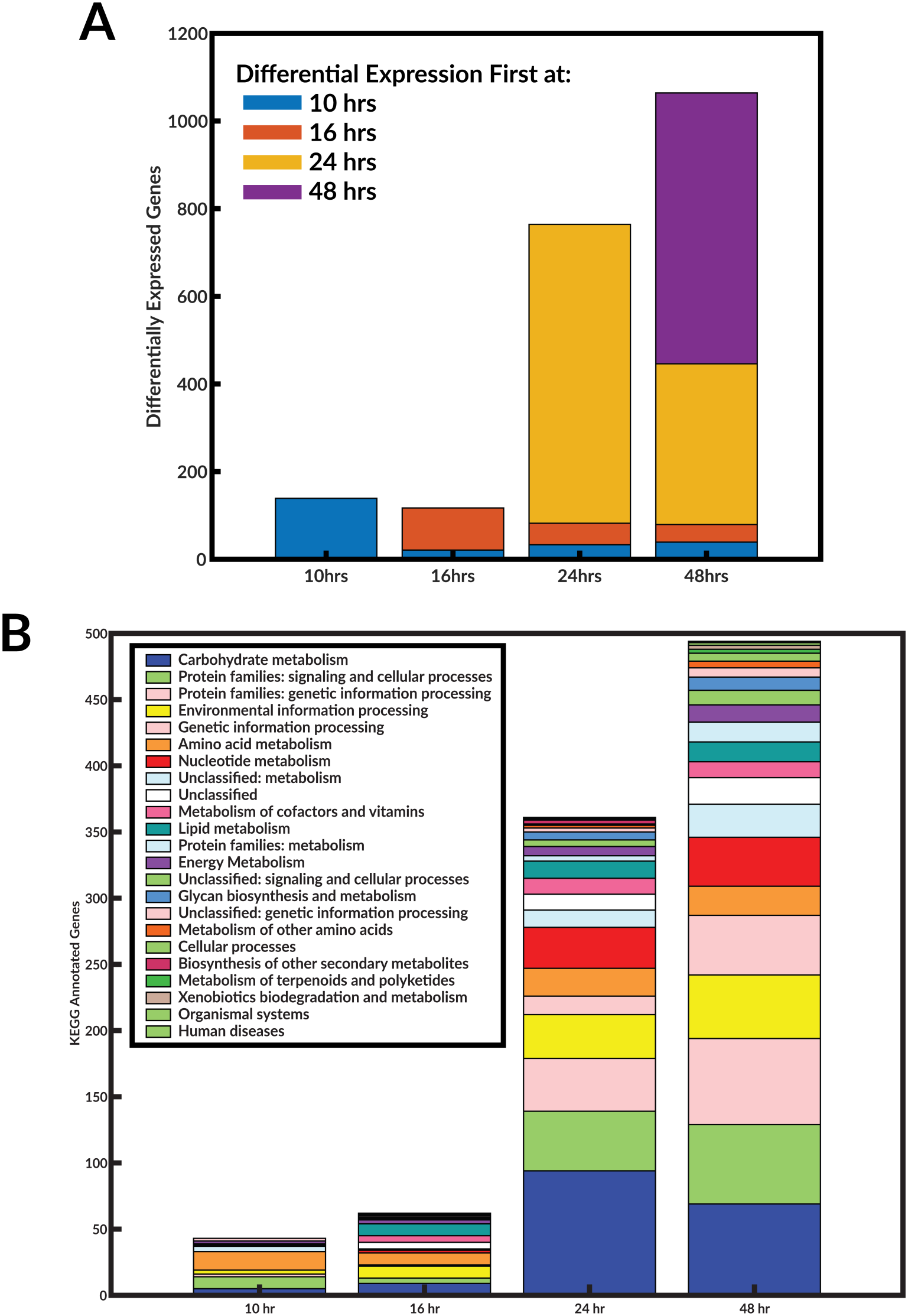
(A)More genes are differentially expressed between co- and monocultured *L. plantarum* cells over time. While about half of the genes that are differentially expressed at 48 h were differentially expressed at earlier time points, most genes that are differentially expressed at 24 h were not differentially expressed at earlier time points.(B) Differentially expressed are distributed across the KEGG annotations. Many differentially expressed genes have a KEGG annotation of genetic information processing related (light pink).

## Supplementary Note 1: Colimitation in co-culture

Classical consumer-resource theory bins resource pairs into two classes, essential and substitutable, described by different equations (21). Held et al. (57) converted the dichotomy into a continuum using the power mean, where the exponent *q* interpolates continuously between essentiality and substitutability. Here we fit *q* to a two-member gut community, and use it to compare growth in monoculture against co-culture. We examine carbon and amino acids as two resources and the growth of *L. plantarum* and *A. pasteurianus* in monoculture versus in co-culture. Carbon and amino acids are essential resources for *L. plantarum* and substitutable for *A. pasteurianus* regardless of monoculture or co-culture. However, *L. plantarum* negligible colimitation in monoculture to widespread colimitation in co-culture. We assess these observations quantitatively using fitted isoclines. This Supplementary Note is a supplement to the Results section in the main text.

### A. Introduction

Growth of a single organism *g*(*R*) on a single limiting resource *R* is conventionally represented with the Monod function,

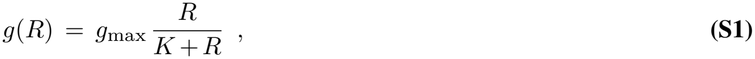

with *g*_max_ the maximum growth rate and *K* the half-saturation constant. With two resources, *R*_1_ and *R*_2_, there are two types of models, representing *essential* and *substitutable* pairs respectively.

**Essential resources** cannot replace one another. For instance, with a carbon source and a nitrogen source, neither alone supports growth. Liebig’s law of the minimum provides a classical description of essential resources in which only the scarcer resource matters,

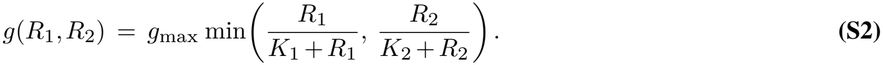

An isocline at a fixed positive growth rate is a right angle. Growth is capped by one resource. Adding the second does nothing unless the first is added too. Other models of essential resources include the product of two Monod functions.

**Substitutable resources** can replace one another. For instance, with two carbon sources, either alone is sufficient for growth, albeit at different rates. The classical description is a weighted sum of two Monod functions,

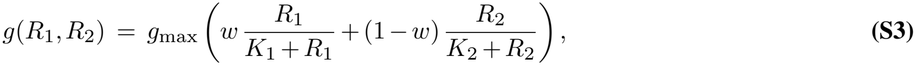

the constant-growth isocline of which is a straight diagonal line in the limit of no saturation. A shortfall in one resource is compensated by a fixed amount of the other.

Equations (S2) and (S3) are the two ends of the dichotomy between essential and substitutable resources.

### B. The experimental system, measurements, and data

*L. plantarum* and *A. pasteurianus* were grown on a 6 × 6 grid of carbon (glucose, lactate, and acetate, *R*_1_) versus amino acids (casamino acids, *R*_2_), each spanning 0 to 100% of the full chemically defined medium in four-fold dilution steps. The measured response throughout is net growth over one 24 h batch cycle,

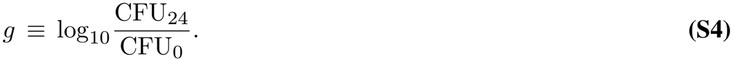

Monoculture growth was measured as maximum OD within 24 h and converted to CFU through a measured standard curve. Each experiment was run in a four-fold grid on three separate days with two biologically independent inocula per day. Co-culture surfaces were produced in the same way except that direct CFU counts were made.

Contours are drawn at *g* = 0 (break-even), *g* = +1, and either *g* = +1.5 and/or *g* = +2, depending on the maximum. The *g* = +2 is the required gain during serial passage, where a 1:100 daily dilution requires two logs of gain per cycle merely to persist.

#### B.1. Model-free data examination

The two zero-resource margins of the grid, with no model and no fitting, show clearly that *R*_1_ and *R*_2_ are essential for *L. plantarum* and substitutable for *A. pasteurianus* (Table 2).

*L. plantarum* grows on neither resource alone. *A. pasteurianus* grows on either. This holds in co-culture as well as in monoculture. However, to evaluate the degree of colimitation within this context, we apply a modeling framework.

### C. Biological question

The biological question is whether being in a community changes how an organism uses its resources. Because Equations (S2) and (S3) have different functional forms, we use the generalized-mean, i.e. power-mean, introduced by Held et al. (57), in supplementary Eq. S12 of that manuscript. Because we focused on yield, we use their model of biomass yield,

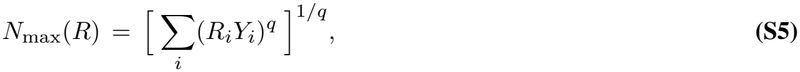

where *R*_*i*_ is the supply of resource *i, Y*_*i*_ its yield coefficient, and *q* an interaction parameter. Held et al note that *q* → −∞ recovers the Liebig form in Eq. (S2), and *q* = −1 gives a harmonic mean. *q <* 0 generally describes essential resources because there is no yield if either resource is missing. *q* = 1 gives the ordinary sum, which is substitutable resources, proportional to Eq. (S3). They derive yield limitation coefficients

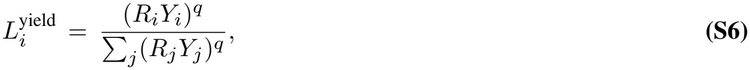

which sum to one by construction.

We take that model as a starting point and make two additions, (i) a saturating response, and (ii) a comparative use of *q* across community contexts (i.e. *L. plantarum* yield with versus without *A. pasteurianus*) rather than just examining a monoculture. We examine a saturating response because Eq. (S5) is unbounded, meaning that if every supply is doubled, the predicted biomass doubles. For total biomass produced from a finite supply that is correct. However, the net growth per batch cycle, i.e. Eq. (S4), saturates, and the measured surfaces plateau. The power mean taken on raw supplies cannot represent a plateau.

To solve this problem, we apply the mean not to the raw supplies but to the *saturated response* to each resource. Writing the Monod response as

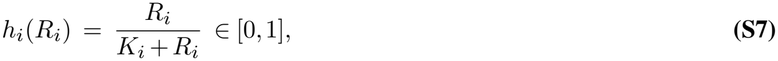

we combine the *h*_*i*_ rather than the *R*_*i*_.

### D. Derivation

The power mean averages two numbers in a way that can be tuned continuously from the minimum to the sum. Let *h*_1_ and *h*_2_ be two non-negative quantities and their weights be *w* and 1 − *w*. Then the power mean,

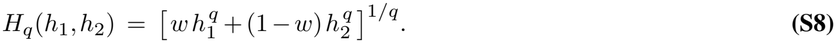

describes the combination of *h*_1_ and *h*_2_ such that when *q* is negative, *H*_*q*_ returns greater weight on the smaller number, because raising a small number to a large negative power produces an enormous sum while large numbers become negligible. As *q* → −∞ the sum inside is dominated entirely by whichever *h*_*i*_ is smaller, and the outer root, 1*/q*, returns the minimum value:

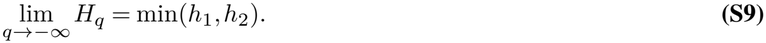

Considering the Monod responses for *R*_1_ and *R*_2_ (Eq. (S7)), the power mean produces the Liebig Eq. (S2). At *q* = 1 the expression reduces to the weighted sum,

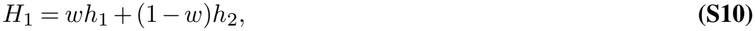

which is the substitutable model, Eq. (S3). Between them, *q* → 0 gives the geometric mean 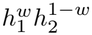, a weighted geometric mean. Thus, a single expression contains both classical models and a continuum connecting them, and *q* is the key parameter modulating the expression along the continuum.

Net growth is then an affine map of this quantity onto the relative growth space,

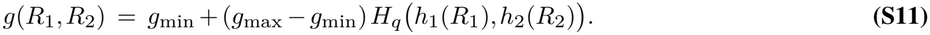

The lower endpoint *g*_min_ represents net change when both resource responses vanish. The six mean-function parameters are *K*_1_, *K*_2_, *w, q, g*_min_, *g*_max_. A residual scale enters the likelihood separately.

The elasticity of *H*_*q*_ with respect to each input is

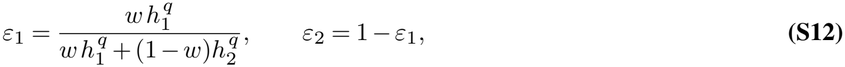

the same form as Eq. (S6) from Held et al, summing to one identically. Their colimitation index, *M*_eff_ = 1*/* max_*i*_ *ε*_*i*_, therefore follows without further assumption. Note that the elasticities must be taken on *H*_*q*_, not on *g*. Because we often have the case where *g*_min_ *<* 0 (e.g. negative net growth), if the elasticities were taken on *g*, the sum (*g* − *g*_min_)*/g* would not equal one (it exceeds one where *g >* 0 and is negative where *g <* 0), and the index would leave its range.

#### D.1. Essential versus substitutable, and single- versus colimitation

Here we differentiate the concepts of essential versus substitutable resources from the concepts of single resource limitation versus colimitation by multiple resources.

##### Are two resources essential or substitutable?

This asks what happens when one resource is *absent*. If neither resource alone supports growth, the pair is essential. If either alone supports growth, the pair is substitutable. Essentiality is a property of a resource pair for a given organism, not a property of the two chemicals. The same carbon and the same amino acids are essential for *L. plantarum* and substitutable for *A. pasteurianus* (Table 2). The question can be evaluated by examining growth at the axes *R*_1_ = 0 and *R*_2_ = 0.

##### Is growth limited by one resource or by both?

This asks how growth responds to a small *increase* in each supply, at one particular supply point. Equation (S12) gives *ε*_*i*_ = *∂* ln *H*_*q*_*/∂* ln *h*_*i*_. For the original supply coordinate, the chain rule gives *∂* ln *H*_*q*_*/∂* ln *R*_*i*_ = *ε*_*i*_(1 − *h*_*i*_). Near saturation a proportional change in supply therefore has little effect, even where the two *h*_*i*_ have equal elasticities. The two elasticities with respect to *h*_*i*_ sum to one. The index *M*_eff_ = 1*/* max_*i*_ *ε*_*i*_ describes the balance of these transformed responses, ranging from 1 to 2. Colimitation is a question about the interior of the resource plane, and it is evaluated locally. Its answer changes from point to point on the resource plane.

To summarize the distinction, essentiality is global and qualitative, and can be determined from the zero-resource boundaries of the resource plane. In the model, shared control is local and is measured in the two saturated response coordinates. Neither property implies the other, as demonstrated by two examples below.

##### Substitutable does not mean colimited

Take the case where *g* = *R*_1_ + *R*_2_, i.e. perfect substitution. Then because *ε*_1_ = *R*_1_*/*(*R*_1_ + *R*_2_) and *ε*_2_ = 1 − *ε*_1_, at (9, 1), (*ε*_1_, *ε*_2_) = (0.9, 0.1) and *M*_eff_ = 1.1, which is single limitation. At (1, 1), (*ε*_1_, *ε*_2_) = (0.5, 0.5) and *M*_eff_ = 2, which is maximal colimitation. For the same organism with the same biochemistry, we can have opposite colimitation given two different resource supply points.

##### Essential does not mean colimited

Take the case where *g* = min(*R*_1_, *R*_2_), i.e. Liebig essential growth limitation. At (9, 1) the gradient lies entirely along *R*_2_, so (*ε*_1_, *ε*_2_) = (0, 1) and *M*_eff_ = 1. At (1, 1), *R*_1_ = *R*_2_, so control is shared, but the gradient does not exist in this case. Everywhere off the diagonal, the gradient exists and (*ε*_1_, *ε*_2_) is either (0, 1) or (1, 0), making *M*_eff_ = 1.

##### Varying definitions of “colimitation”

In this manuscript, we use the term colimitation consistently with Held et al. (57) and with the definitions above. We note, however, that the term has varying definitions in the literature. And often the term is taken colloquially to mean that neither resource alone is sufficient, which is a statement about essentiality. Above, we have explicitly stated our usage to be distinct from that definition.

We acknowledge varying definitions and point readers to the following for clarifications on some of the intricacies of colimitation that we avoid here. Saito et al. (76) divide colimitation into three biochemical types: independent (Type I), biochemical substitution (Type II), and biochemically dependent (Type III). Harpole et al. (77) give a community-scale classification of factorial nutrient-addition experiments, distinguishing simultaneous colimitation, independent colimitation, serial limitation, and single limitation, describing the response to an addition experiment rather than the local gradient.

#### D.2. q controls the width of the colimited band in the 2D resource plane

While logically separated, essentiality and colimitation are functionally related through the family of *H*_*q*_ (Eq. (S8)). Below, we combine the fitting of *q* in *H*_*q*_, the calculation of *M*_eff_, and the examination of the zero resource growth responses to determine the extent of colimitation versus a change in essentiality when the context is changed between monoculture and co-culture.

We define the log ratio of the two saturated responses as

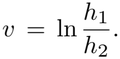

Dividing the numerator and denominator of Eq. (S12) by *wh*_1_^*q*^ gives

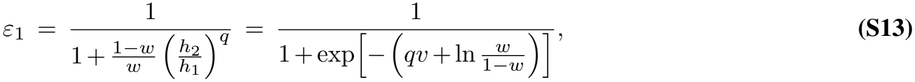

since (*h*_2_*/h*_1_)^*q*^ = *e*^−*qv*^ and 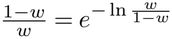. This is a logistic function of the log ratio with steepness |*q*|.

The following three points can be drawn from Eq. (S13).

1. **Equal control occurs at a specific response ratio for finite nonzero** *q*. For 0 *< w <* 1 and finite *q* ≠ 0, the responses have equal elasticity when *qv* = − ln[*w/*(1 − *w*)], provided that ratio lies in the sampled range. At *q* = 0, the elasticities are constant at *w* and 1 − *w*. In the exact Liebig limit, the derivative is undefined on the tie line.
2. *q* **sets the width of the colimitation band**. For finite *q* ≠ 0, *M*_eff_ ≥ 3*/*2 requires |*qv* + ln[*w/*(1 − *w*)]| ≤ ln 2. The band has width 2 ln 2*/*|*q*| in *v* = ln(*h*_1_*/h*_2_), or 2 log_10_ 2*/*|*q*| in base-10 log response ratio.
3. **The sign and the magnitude of** *q* **answer different questions**. For *q* ≤ 0, the limiting value of *H*_*q*_ on either axis is zero. For *q >* 0, *H*_*q*_ can be positive on an axis. Positive net population gain also depends on the endpoints in Eq. (S11). We use the observed margins to classify the resource requirements (Table 2).

##### Note for colimitation inference

Because one exponent sets both the sign and the steepness, fitting *q* allows inference about the relative importance of essentiality versus colimitation only within the context of the zero-resource controls (Table 2).

**Fig. S13.**
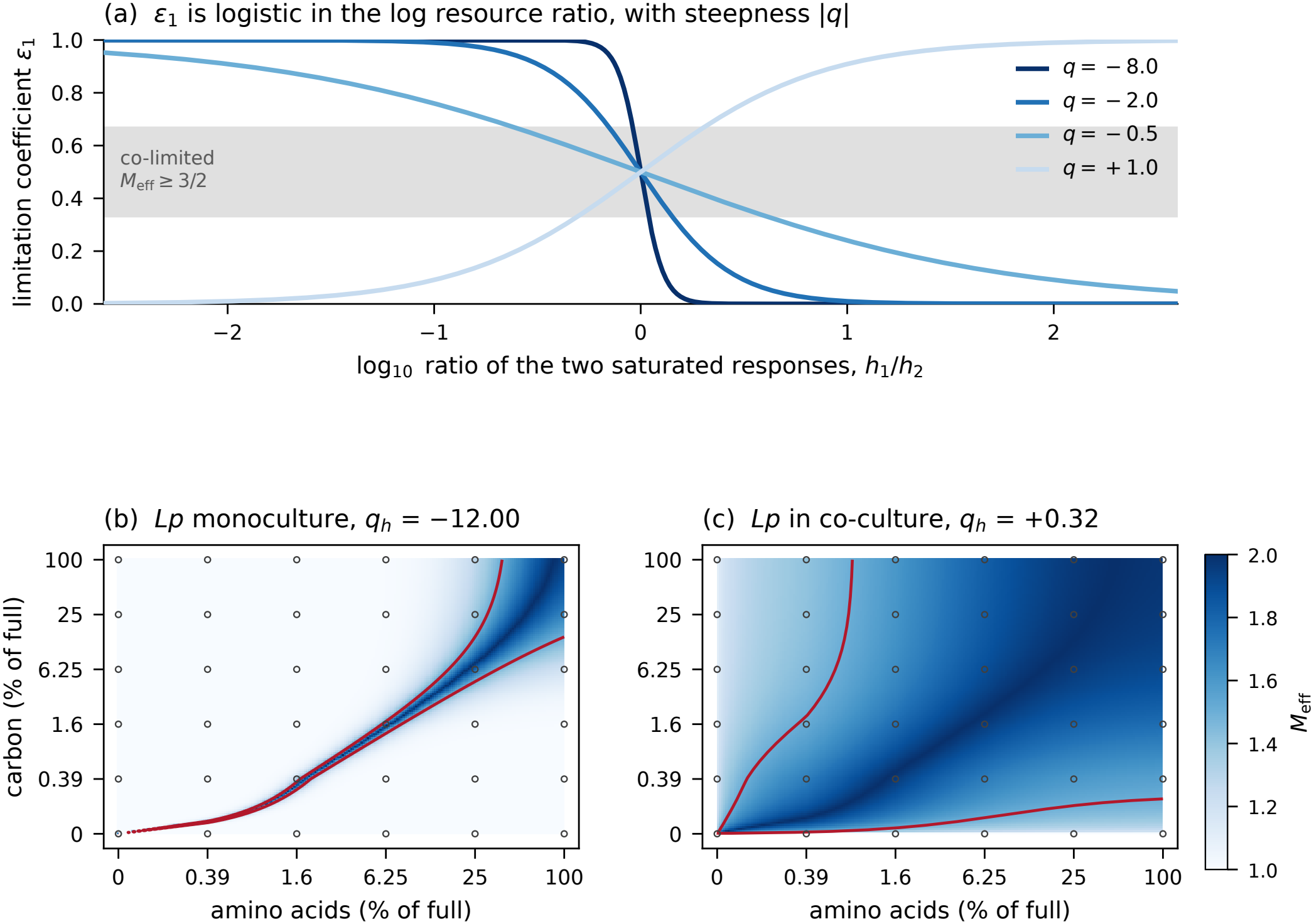
The colimited band for *L. plantarum* in monoculture vs co-culture. **(A)** Within the generalized-mean family the limitation coefficient, *ε*_1_, is logistic in the log ratio of the two saturated responses, with steepness |*q*| (Eq. (S13)). For finite nonzero exponents, the crossing denotes equal control by both resources. *q* sets the width of the region where colimitation occurs, shaded here at 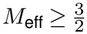 and of width 2 ln 2*/*|*q*|. The limitation curves run in opposite directions either side of *q* = 0, indicating that for essential resources the scarcer resource holds control, and for substitutable ones the more abundant one does. **(B, C)** *M*_eff_ over the 2*D* resource gradient for *L. plantarum* from the contour fits of §G, with the measured points (small circles) and the 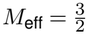 boundary (red lines).

### E. Fitting *q* to the monocultures

For *L. plantarum* monoculture the fitted exponent reached its lower bound, *q*_*h*_ = −12.00 (95% bootstrap interval [−12.00, −7.78]). Using the upper interval endpoint gives a band width of 0.08 in log_10_(*h*_1_*/h*_2_). For *A. pasteurianus*, all bootstrap fits reached the upper bound of +1.00. Growth on the zero-resource margins independently establishes which resource groups support growth alone (Table 2).

### F. Isocline equations

Setting *g* = *g*^*∗*^ in Eq. (S11) and writing *φ* = (*g*^*∗*^ − *g*_min_)*/*(*g*_max_ − *g*_min_),

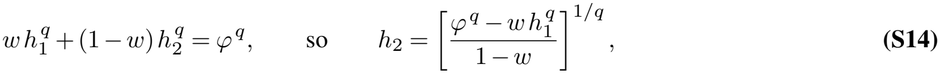

and *R*_2_ follows by inverting Eq. (S7), *R*_2_ = *K*_2_*h*_2_*/*(1 − *h*_2_), providing the isocline.

### G. Fitting the isoclines to the data

We fit the isoclines in two stages. In Stage 1 we fit Eq. (S11) to all measurements to find *q*_*h*_ (§K). In Stage 2, we first trace empirical contours using bilinear interpolation of the measured grid, sweeping both amino acids at each carbon value and carbon at each amino acid value. Next, we hold *q*_*h*_ fixed and refit the remaining parameters to the empirical contour points. The reason for the two part fit is that the Stage 1 fit distributes the residuals to the steepest part of the surface. Refitting to the contours moves the residuals there.

**Table S1.** Median nearest-point distances between fitted and empirical contours, in grid cells. Each reported median is less than one third of a grid cell.

| Panel | Surface | isocline levels | median, gap, grid cells |  |  |
|---|---|---|---|---|---|
| Fig. 2A | *L. plantarum* monoculture | +0 / +1 / +2 | 0.03 | 0.01 | 0.15 |
| Fig. 2B | *A. pasteurianus* monoculture | +0 / +1 / +1.5 | 0.08 | 0.07 | 0.17 |
| Fig. 2E | *L. plantarum* in co-culture | +0 / +1 / +2 | 0.20 | 0.13 | 0.25 |
| Fig. 2F | *A. pasteurianus* in co-culture | +0 / +1 / +1.5 | 0.16 | 0.20 | 0.28 |

All fits in this work use Monod responses, Eq. (S7). *A. pasteurianus* is inhibited at the highest carbon concentrations. We introduce Haldane functions later to describe the inhibition, but do not use them for fitting.

#### G.1. Model selection using Akaike’s information criterion (AIC)

Eq. (S11) can produce the Liebig minimum, the weighted geometric mean of Monod responses, and weighted sum Monod growth by holding *q* at −∞, 0 and 1 respectively. These can be compared head to head with the free-exponent fit. Below, we use the AIC to distinguish between the forms.

The AIC (78) sets the relative gain in goodness of fit against the complexity of an increased number of parameters. For a model with *k* estimated parameters and maximized likelihood 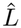,

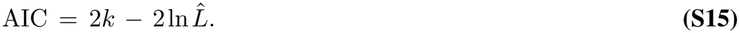

Lower AIC indicates a better model.

For co-culture, fitted by least squares with constant Gaussian error, the likelihood can be written in terms of the residual sum of squares *S* = ∑_*i*_(*y*_*i*_ − *ŷ*_*i*_)^2^ over *n* observations, and (S15) becomes

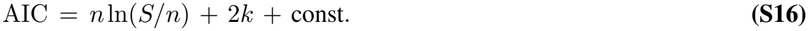

The constant is identical for every model fitted to the same observations, so we drop it here. Equation (S15) is asymptotic in *n/k*, so we rank every surface by the corrected AIC (79),

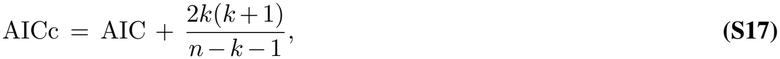

which additionally favors smaller models as *n* decreases. We also report the Akaike weight,

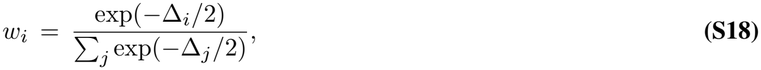

where Δ_*i*_ = AICc_*i*_ − min_*j*_ AICc_*j*_. The weight is the relative plausibility of model *i* among those compared, and sums to 1 across the set.

**Table S2.** Akaike weight of each model on each surface, with ΔAICc against the best model on that surface in parentheses. Weights are computed over the four models and sum to one across each row. All four columns are Eq. (S11) with the exponent fixed or free. *k* is 5, 6, 6 and 7 respectively. “mult.” is the weighted geometric mean of Monod responses, 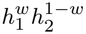. *n* = 216 for each monoculture. *n* = 288 for each co-culture. Weights compare models within a row, not across rows. The last column gives the free exponent with its 95% bootstrap interval; −12 and +1 are the limits of the fitted range.

|  |  | Liebig | mult. | additive | free *q* | *q<sub>h</sub>* |
|  |  | *q<sub>h</sub>* → −∞ | *q<sub>h</sub>* = 0 | *q<sub>h</sub>* = 1 | fitted | [95%] |
|---|---|---|---|---|---|---|
| Fig. 2A | *L. plantarum* monoculture | 0.968 (0.0) | <0.001 (55.9) | <0.001 (269.2) | 0.032 (6.8) | −12.00 [−12.00, −7.78] |
| Fig. 2B | *A. pasteurianus* monoculture | <0.001 (217.1) | <0.001 (162.3) | 0.744 (0.0) | 0.256 (2.1) | +1.00 [+1.00, +1.00] |
| Fig. 2E | *L. plantarum* in co-culture | <0.001 (137.2) | <0.001 (50.4) | <0.001 (223.5) | >0.999 (0.0) | +0.32 [+0.28, +0.35] |
| Fig. 2F | *A. pasteurianus* in co-culture | <0.001 (93.7) | <0.001 (63.7) | 0.741 (0.0) | 0.259 (2.1) | +1.00 [+1.00, +1.00] |

#### Results of model selection by AIC

For *L. plantarum* monoculture the Liebig minimum is the best model outright, carrying an Akaike weight of 0.968 against 0.032 for the free exponent, consistent with strictly essential resources established in Table 2. In co-culture, the free exponent is the best model for *L. plantarum* in co-culture at *q*_*h*_ = +0.32 [+0.28, +0.35], with weight *>*0.999; the multiplicative form is 50.4 behind in AICc, Liebig 137.2 and the weighted sum 223.5. The free exponent describes the interior curvature, while the measured margins establish whether each resource group supports net growth on its own.

For *A. pasteurianus*, the additive model is favored over the free exponent, with weights of 0.744 against 0.256 in monoculture, and 0.741 against 0.259 in co-culture. The results are consistent with the resources being substitutable as in Table 2.

These comparisons help guide which model the data support.

**Fig. S14.**
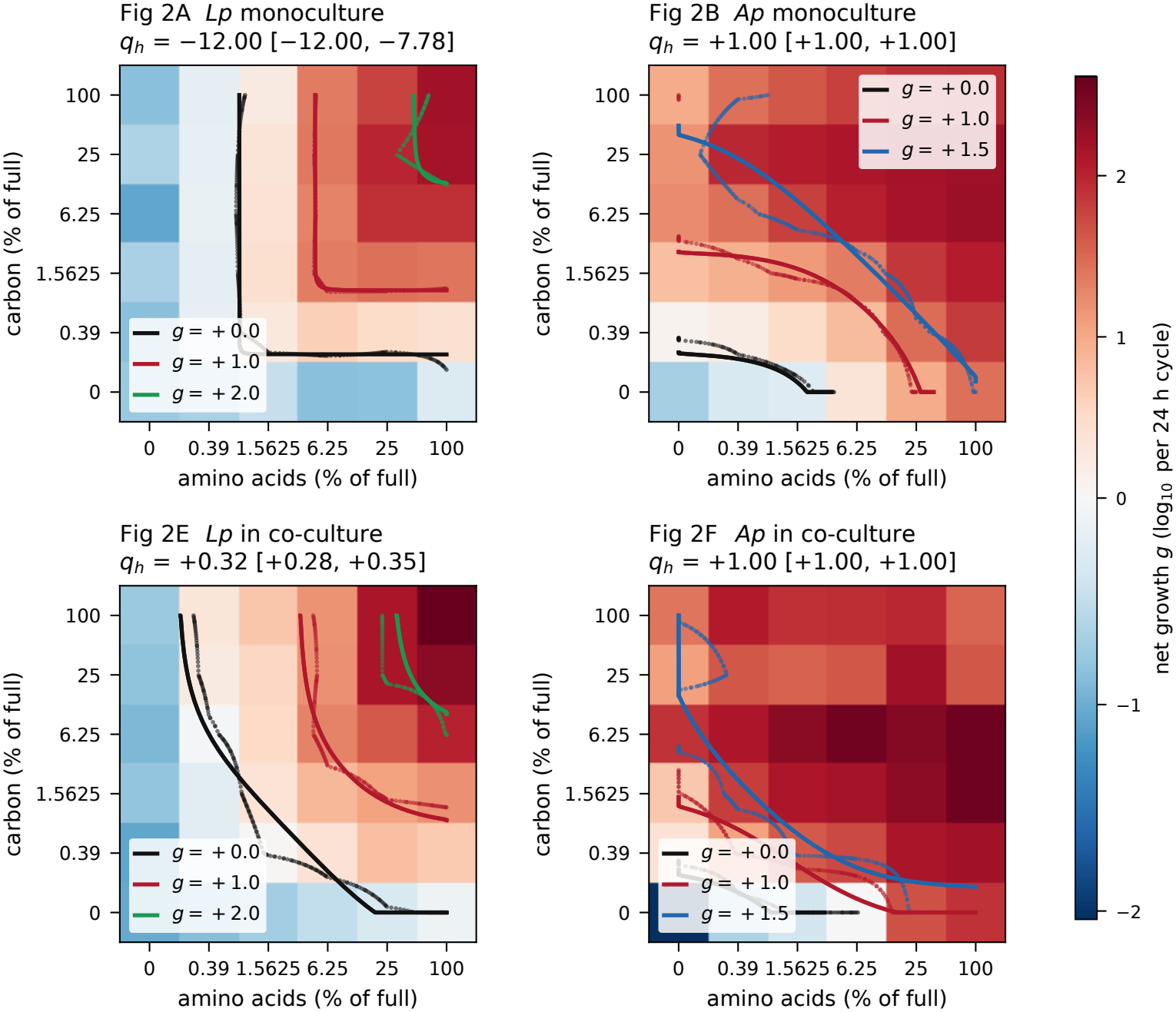
Measured surfaces and fitted isoclines. Cells are mean net growth, over the six inocula of the four-fold series for monoculture and over eight replicates for co-culture. Points are empirical contours traced on a bilinear interpolation of the measured 2*D* resource gradient. Curves are the fitted isocline model for contours of Eq. (S11) with *q*_*h*_ held at its surface-fit value and the remaining parameters fitted to those points. Axes are the measured dilution levels, with the continuous model mapped onto them by log interpolation. The 0% row and column, which have no logarithm, sit at the ends. Titles give *q*_*h*_ with its 95% bootstrap interval; −12 and +1 are the limits of the fitted range.

#### Co-culture

The *q*_*h*_ fit for *L. plantarum* in co-culture is *q*_*h*_ = 0.32, compared to *q*_*h*_ = −12 for monoculture. For *A. pasteurianus, q*_*h*_ = 1 in mono- or co-culture. However, in co-culture *L. plantarum* still fails to grow on carbon alone or on amino acids alone, indicating that the resources remain essential. What changed was the degree of colimitation in the interior of the 2*D* resource gradient. Notably, the corner of the isocline softened dramatically (Fig. S14). The band in log_10_(*h*_1_*/h*_2_) widened from approximately 0.08 at the upper bootstrap width limit in monoculture to approximately 1.9 in co-culture.

Thus, the same organism in two contexts differs not in which resources it requires but in how wide a region of supply space leaves it dependent on both. Making this distinction depends both on the power mean model with continuous *q* (Eq. (S5)) as well as on the evaluation of the zero-resource boundaries.

### I. Inhibition at high carbon, and the Haldane form

*A. pasteurianus* grows less at the two highest carbon levels than at intermediate ones. A Monod response is monotonic and cannot produce the decline in growth for high carbon. The standard model to accommodate the decline is the Haldane-Andrews model (80), which adds a self-inhibition term,

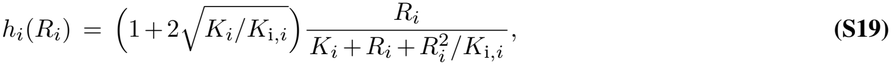

normalized to a peak of one, with *K*_i,*i*_ → ∞ recovering the Monod form. Substituting into Eq. (S11) produces a quadratic rather than linear or hyperbolic isocline, accommodating *A. pasteurianus*’s inhibition at high carbon.

### J. Relation to prior work

León and Tumpson (81) introduced the widely used framework of competition for two complementary or substitutable resources that we also use here. The multiplicative and synthesizing-unit alternatives to Liebig derive from Kooijman’s synthesizing-unit framework (82), and formal comparisons of models have been made, e.g. see Tang and Riley (83) differentiating the goodness of each model compared as discrete alternatives. In contrast, we use the continuous interpolation between essential and substitutable models introduced by Held et al. (57), specifically the generalized-mean yield model. They define *q*, derive the limitation coefficients, and fit the model to an *E. coli* two-resource grid. We adopt their approach as well as the standard definitions of colimitation that were introduced by Saito et al. (76) and Harpole et al. (77). As we note in §D.1, these definitions of colimitation are separate from but linked to the resource-class.

### K. Preprocessing and fitting

#### Standard curve

We calculated standard curves of CFUs against spectrophotometer OD over four replicates at ten OD levels as,

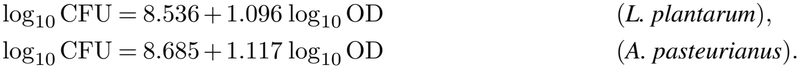

The fitted CFU counts increase slightly more than linearly with OD across the calibration range.

Monoculture surfaces are based on OD and co-culture surfaces are based on CFU measurements. Every model here has the form *g* = *g*_min_ +(*g*_max_ − *g*_min_)*F* with *F* ∈ [0, 1] providing the shape. We acknowledge that this does not equate peak OD over 24 h with viable count in the same range, but our findings do not rest on a precise equivalency but just the general shape of the growth surface on the 2*D* resource gradient. Moreover, the shapes of the surfaces on the 2*D* resource gradient for maximum growth rate, maximum OD, and CFUs all match, indicating that all three metrics give consistent results.

#### Fitting

Every fit uses Eq. (S11) with Monod responses.

#### Intervals

Every interval is a 95% bootstrap percentile interval from 400 resamples.

#### Inoculum normalization

Starting CFU or OD was measured per replicate and pooled using the geometric mean.

### L. Identifiability

The exponent *q*_*h*_ was fitted to growth at every measured concentration (Eq. (S11)). A second exponent, *q*_*R*_, describes only the shape of the measured contours based on empirical contours on the 2*D* resource gradient. It uses raw concentrations and a single saturation curve,

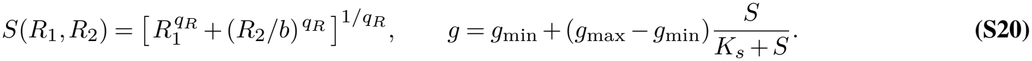

This is Held et al.’s Eq. (S5) with unequal weights, combined with one saturation curve rather than one per resource. At *q*_*R*_ = 1 the isocline is a straight, diagonal line. Unlike *q*_*h*_, *q*_*R*_ is fitted to empirical contour points of Fig. S14, not to the growth measurements.

**Table S3.** The contour exponent *q*_*R*_, fitted to the empirical contours of each panel on the full grid. RMS is the root-mean-square distance between empirical and fitted contours.

| Panel | Surface | *q<sub>R</sub>* | *b* | *K<sub>s</sub>* | RMS | region |
|---|---|---|---|---|---|---|
| Fig. 2A | *L. plantarum* monoculture | −3.60 | 4.03 | 0.85 | 0.04 | full grid |
| Fig. 2B | *A. pasteurianus* monoculture | +0.41 | 13.00 | 0.90 | 0.13 | full grid |
| Fig. 2E | *L. plantarum* in co-culture | −0.78 | 3.73 | 1.35 | 0.07 | full grid |
| Fig. 2F | *A. pasteurianus* in co-culture | +0.32 | 34.57 | 0.14 | 0.22 | full grid |

## Notes

### Competing Interest Statement

The authors have declared no competing interest.

